# Multi-Omics Analysis of MpkA-Dependent Phospholipid Metabolism in Response to Ergosterol-Disrupting Agents in *Aspergillus nidulans*

**DOI:** 10.64898/2026.12.19.775340

**Authors:** JungHun Lee, Pavankumar Umashankar, Shakib N. Ejardar, Alexander G. Doan, Walker D. Huso, Michael J. Betenbaugh, Ranjan Srivastava, Steven D. Harris, Mark R. Marten

## Abstract

Invasive aspergillosis causes substantial mortality, particularly among immunocompromised patients. The fungal cell wall is a key antifungal target, and the terminal MAP kinase in the cell wall integrity pathway, MpkA, coordinates adaptation to cell wall stress. In addition to the wall, ergosterol-containing fungal membranes are also important antifungal targets. However, MpkA involvement in response to disrupted ergosterol homeostasis remains unclear. Here, we studied the model fungus *Aspergillus nidulans* to examine the role of MpkA during exposure to lovastatin and amphotericin B, two agents that disrupt ergosterol homeostasis. In an *mpkA+* strain, proteomic analysis showed both agents altered the abundance of proteins across multiple metabolic pathways, including phospholipid metabolism, and qPCR showed MpkA-dependent changes in transcript levels of phospholipid metabolism genes. In an otherwise isogenic *mpkA-* strain, these changes were markedly attenuated, with only a few genes affected. Phosphoproteomic analysis likewise revealed changes in phosphorylation of lipid metabolism proteins. Consistent with these observations, lipidomic profiling showed that, in the *mpkA+* strain, lysophosphatidylethanolamine (LPE) increased after lovastatin treatment, whereas both lysophosphatidylcholine (LPC) and LPE increased after amphotericin B treatment. In contrast, total lysophospholipid abundance did not change significantly in the *mpkA-* strain under either treatment. Together, these findings indicate that in addition to the established role it plays in cell wall integrity, MpkA also plays a role in membrane lipid homeostasis through regulation of phospholipid metabolism and lysophospholipid levels in response to ergosterol-disrupting agents.

## Introduction

Fungal pathogens pose a significant and increasing challenge to human health, especially in individuals with compromised immune systems (Denning, 2024). Globally, invasive fungal diseases are estimated to occur in approximately 6.5 million people each year (Denning, 2024). These infections are associated with nearly 3.8 million annual deaths, with fungal disease itself estimated to account directly for approximately 2.5 million of these fatalities (Denning, 2024). Among clinically important fungi, *Aspergillus* species are major causative agents of invasive infections. Invasive aspergillosis is estimated to affect more than 2 million people annually and is associated with substantial mortality, particularly among immunocompromised patients (Bongomin et al, 2017; Denning, 2024). The considerable health burden associated with fungal infections underscores the need for a better understanding of fungal physiology, stress responses, and adaptive mechanisms.

The fungal cell wall represents an attractive target for the treatment of aspergillosis because it is essential for fungal survival and contains structural components that are absent from human cells (Chelius et al, 2020; Chelius et al, 2019; Valiante et al, 2015). However, fungi possess adaptive mechanisms that enable them to sense and respond to cell wall damage. Central to this response is the cell wall integrity (CWI) signaling pathway, which detects cell wall stress and coordinates cellular responses required to maintain and restore cell wall integrity (Chelius et al, 2020; Chelius et al, 2019; Doan et al, 2025; Lee et al, 2026; Valiante et al, 2015). In *Aspergillus nidulans*, the CWI pathway includes a mitogen-activated protein kinase (MAPK) cascade that regulates cell wall remodeling, including α-1,3-glucan biosynthesis (Fujioka et al, 2007). MpkA, the terminal MAPK of this cascade, therefore, serves as a key regulator linking cell wall stress signaling to downstream responses that preserve cell wall integrity (Doan et al, 2025; Fujioka et al, 2007; Levin, 2005; Víglaš & Olejníková, 2021). Understanding MpkA-mediated regulation is thus important for elucidating how fungi adapt to perturbations of the cell wall, particularly in the context of cell wall-targeting antifungal strategies.

In addition to the cell wall, the fungal cell membrane represents another major target of antifungal therapy (Alcazar-Fuoli & Mellado, 2012; Dhingra & Cramer, 2017). Ergosterol is the predominant sterol in fungal cell membranes (Alcazar-Fuoli & Mellado, 2012; Misslinger et al, 2017). In fungi, ergosterol plays critical roles in maintaining cellular function by regulating membrane proteins and supporting processes such as membrane microdomain organization, endocytosis, vacuolar fusion, cell division, and signaling (Anderson et al, 2014; Heese-Peck et al, 2002; Jin et al, 2008; Kato & Wickner, 2001; te Welscher et al, 2012). Unlike fungal cells, human cells do not synthesize ergosterol but instead use cholesterol as their major membrane sterol (Alcazar-Fuoli & Mellado, 2012; Dhingra & Cramer, 2017). This distinction makes ergosterol and its biosynthetic pathway attractive targets for antifungal therapy (Alcazar-Fuoli & Mellado, 2012; Dhingra & Cramer, 2017). Ergosterol biosynthesis originates from the mevalonate pathway, a metabolic pathway that generates essential isoprenoid precursors required for diverse cellular processes (Dhingra & Cramer, 2017; Song et al, 2025). In fungi, mevalonate-derived intermediates provide the precursors required for ergosterol biosynthesis and therefore contribute to the maintenance of cell membrane structure and function (Dhingra & Cramer, 2017; Song et al, 2025). Consequently, perturbation of the mevalonate pathway can have broad effects on fungal growth, membrane homeostasis, and cellular signaling (Alcazar-Fuoli & Mellado, 2012; Dhingra & Cramer, 2017; Song et al, 2025).

Lovastatin is an inhibitor of 3-hydroxy-3-methylglutaryl-coenzyme A (HMG-CoA) reductase, the enzyme responsible for converting HMG-CoA to mevalonate (Krukemyer & Talbert, 1987). By inhibiting this early and rate-limiting step, lovastatin reduces metabolic flux through the mevalonate pathway and consequently limits the production of downstream isoprenoid metabolites, including ergosterol (Dhingra & Cramer, 2017; Krukemyer & Talbert, 1987). In contrast, amphotericin B acts directly on ergosterol, a major downstream product of the mevalonate pathway and an essential component of the fungal cell membrane (Anderson et al, 2014). Amphotericin B interacts with ergosterol and disrupts ergosterol-dependent membrane organization and function, ultimately compromising fungal cell viability (Anderson et al, 2014). Thus, investigating the effects of lovastatin and amphotericin B provides complementary approaches to understanding the cellular consequences of perturbing the mevalonate pathway and ergosterol-dependent membrane homeostasis.

Previous studies have examined the roles of MAP kinases in fungal responses to cell membrane stress (Guirao-Abad et al, 2020; Jang et al, 2024; Kim et al, 2015; Ko et al, 2009; LaFayette et al, 2010). Others have shown that MAP kinase signaling contributes to lipid homeostasis (Fernandes et al, 2023; Nunez et al, 2008). However, much of this work has focused on yeasts (Guirao-Abad et al, 2020; Jang et al, 2024; Kim et al, 2015; Ko et al, 2009; LaFayette et al, 2010; Nunez et al, 2008). In filamentous fungi, it remains unclear how MAP kinase signaling affects phospholipid metabolism and composition during exposure to agents that disrupt ergosterol homeostasis.

To clarify how MAP kinase signaling is involved in membrane lipid remodeling, a systems biology methodology can be used, as this approach has the potential to reveal changes across biomolecular networks (Spivey, 2004). Omics approaches support systems biology by providing a broad view of molecular changes across a biological system (Spivey, 2004). Proteomics is the large-scale study of the proteins expressed by a biological system, including their abundance and post-translational modifications (Jiang et al, 2024; Lee et al, 2026). Because proteins carry out most cellular processes, proteomic analysis can reveal how cells respond to environmental stress at a functional level (Aebersold & Mann, 2016). Discovery proteomics measures changes in protein abundance (Aebersold & Mann, 2016; Jiang et al, 2024; Lee et al, 2026). Phosphoproteomic analysis is a complementary approach which examines changes in protein phosphorylation, a modification central to many signaling pathways (Aebersold & Mann, 2016; Jiang et al, 2024; Lee et al, 2026). Combining these approaches is therefore useful for investigating how MpkA influences both cellular processes and signaling responses when *Aspergillus nidulans* is exposed to agents that disrupt ergosterol homeostasis. Broad proteome profiling in this organism is feasible: using DIA-PASEF with a short analytical gradient, Lee et al. (2026) identified proteins representing 37% of the annotated *A. nidulans* proteome (Jiang et al, 2024; Lee et al, 2026; Meier et al, 2020). On top of that, lipidomic analysis enables the large-scale examination of lipid species and their abundance in biological samples (Wenk, 2005; Züllig et al, 2020). By measuring changes in lipid composition, lipidomics can provide direct evidence of membrane lipid remodeling in response to stress (Wenk, 2005; Züllig et al, 2020). Because MpkA is a signaling kinase, its effects propagate across multiple layers of cellular regulation. Integrating proteomic, phosphoproteomic, and lipidomic analyses allows these layers to be examined together, linking changes in signaling and protein abundance to the membrane lipid composition that ergosterol-targeting agents ultimately perturb.

In this study, we compared otherwise isogenic *mpkA* + and *mpkA* - strains of the model fungus *Aspergillus nidulans*, following exposure to either lovastatin or amphotericin B, to investigate the role of MpkA in response to disrupted ergosterol homeostasis. We used a proteomic analysis approach to identify changes in both the whole-proteome and the phospho-proteome. We then used quantitative PCR (qPCR) to examine transcription levels of selected genes and analyzed all the data in the context of metabolic pathways. Finally, we used lipidomic analysis to measure changes in lipid abundance and relate them to the observed molecular responses. Our data imply that MpkA mediates the cellular response to disruption of ergosterol homeostasis.

## Materials and Methods

### Strains and culture

*Aspergillus nidulans* strains A1405 (*pyrG^Af^; pyrG89; wA3; argB2; ΔnkuA^ku70^::argB pyroA4; sE15 nirA14 chaA1 fwA1*) and A1404 *(ΔmpkA::pyrG^Af^; pyrG89; wA3; argB2; ΔnkuA^ku70^::argB pyroA4; sE15 nirA14 chaA1 fwA1*) were obtained from the Fungal Genetics Stock Center (Manhattan, KS, USA) (De Souza et al, 2013; McCluskey et al, 2010). Spores were harvested after 3 days of cultivation on MAGV-S agar medium at 28 °C containing 20 g/L malt extract, 20 g/L agar, 20 g/L glucose, 2 g/L peptone, 308 g/L sucrose, 0.1% (v/v) Hunter’s trace elements, and 0.1% (v/v) vitamin solution. For seed cultures, 10^7^ spores were inoculated into 50 mL of YGV medium containing 5 g/L yeast extract, 20 g/L glucose, 0.1% Hunter’s trace elements, and 0.1% vitamin solution (pH 3.3) in 250 mL Erlenmeyer flasks and incubated at 30 °C and 250 rpm for 18 hr. The entire seed culture broth was then transferred to 1.2 L of YGV medium (pH 6.5) in a 2.8 L Fernbach flask and cultured for an additional 20 hr.

### Stress agent treatment

After 20 hr of scale-up cultivation, 50 mL aliquots of the culture were transferred to 250 mL Erlenmeyer flasks and treated in triplicate with lovastatin (MilliporeSigma, MA, USA) or amphotericin B (Medisca, QC, Canada) at final concentrations of 20 μM and 0.03 μM, respectively. These concentrations were chosen because they reduced viability to approximately 80% of the no drug control in a coverslip assay, allowing cellular responses to be assessed under sublethal stress (Doan et al, 2025) (**Supplementary Figure S1**). Cultures were incubated at 30 °C and 250 rpm, and samples were harvested 10 min after treatment for whole-proteome and phospho-proteome analyses. Additional samples were harvested 2 hr after treatment for whole-proteome analysis.

### Proteomics sample preparation

Samples for proteomic analysis were prepared as previously described by (Lee et al, 2026). Culture broth was filtered through Miracloth, and the retained biomass was rinsed with deionized water, immediately frozen in liquid nitrogen, and stored at −80 °C until lysis. The biomass was ground using a mortar and pestle and mixed with an equal volume of TNE buffer (20 mM Tris-HCl, pH 7.4, 150 mM NaCl, and 2 mM EDTA). The mixture was rotated at 15 rpm and 4 °C for 10 min, then centrifuged at 10,000 g and 4 °C for 10 min. The supernatant was collected, and protein concentrations were determined using a bicinchoninic acid (BCA) assay (Pierce, Rockford, IL, USA). The remaining supernatant was stored at −80 °C until peptide preparation.

For each sample, 500 μg of protein was used for digestion by filter-aided sample preparation (FASP) (Chelius et al, 2019; Lee et al, 2026; Wiśniewski et al, 2009). Proteins were precipitated with five volumes of ice-cold acetone. The resulting pellet was washed twice with 500 μL of ice-cold acetone, with centrifugation at 15,000 rpm and 4 °C for 15 min after each wash. The pellet was air-dried then dissolved in 1.25 mL of denaturation solution containing 8 M urea, 8 mM TCEP-HCl, and 100 mM ammonium bicarbonate, and incubated at 37 °C for 1 hr. The sample was divided into three aliquots, each transferred to a 0.5 mL Amicon Ultra centrifugal filter with a 3 kDa molecular weight cutoff (MilliporeSigma, MA, USA). The filters were centrifuged at 14,000 g at room temperature for 15 min, and the flow-through was discarded. Subsequently, 400 μL of alkylation solution containing 8 M urea, 50 mM iodoacetamide (IAA), and 100 mM ammonium bicarbonate was added to each filter, and the samples were incubated at room temperature in the dark for 1 hr. The filters were then centrifuged at 14,000g at room temperature for 15 min. Next, 50 μL of 500 mM DTT was added to each filter, followed by centrifugation under the same conditions. The retained samples were washed four times with 400 μL of 50 mM ammonium bicarbonate per wash, using the same centrifugation conditions. The retained proteins were recovered from the filters, and protein concentrations were determined using a BCA assay. The recovered proteins were digested with Trypsin/Lys-C (Promega, WI, USA) at an enzyme-to-protein ratio of 2% (w/w) at 37 °C for 18 hr. Digestion was stopped by adding trifluoroacetic acid to a final concentration of 0.1% (v/v).

The resulting peptides were desalted using a 30 mg HLB cartridge (Waters, MA, USA) (Lee et al, 2026). The HLB cartridge was conditioned with 1 mL of acetonitrile containing 0.1% formic acid and equilibrated three times with 1 mL of 0.1% formic acid. The peptide sample was loaded onto the cartridge and washed three times with 0.1% formic acid. Peptides were eluted sequentially with 100 μL each of 40%, 60% (twice), 80%, and 100% acetonitrile. The eluates were dried in SpeedVac and stored at −80 °C until analysis. For phosphoproteomic analysis, desalted peptides were subjected to phosphopeptide enrichment using the High-Select TiO₂ Phosphopeptide Enrichment Kit (Thermo Scientific, MA, USA), following the manufacturer’s instructions and the method described by Lee et al. (2026) (Lee et al, 2026). The eluates were dried in SpeedVac and stored at −80 °C until analysis.

### LC/MS analysis for proteomics

For each analysis, peptides were dissolved in 0.1% formic acid in 2% acetonitrile at 0.5 μg/μL, and 1 μg (2 μL) was injected. LC-MS/MS was performed at the Molecular Characterization and Analysis Complex (MCAC), University of Maryland, Baltimore County (UMBC), using a timsTOF Pro 2 mass spectrometer coupled to a nanoElute LC system (both Bruker, MA, USA). Peptide separation was carried out at 50 °C on a PepSep C18 column (15 cm × 75 μm, 1.9 μm particles; Bruker, MA, USA) with an 18 min linear gradient of 5–30% acetonitrile in 0.1% formic acid, after which acetonitrile was rapidly raised to 95%. For whole-proteome DIA-PASEF analysis, we used a slightly modified version of our previously described method (Lee et al, 2026). The acquisition scheme consisted of 8 PASEF ramps with 14-16 MS/MS windows, giving a cycle time of 0.95 s. Window placement was guided by the ion mobility and charge state distribution of doubly charged precursors from DDA-PASEF data. For phosphor-proteome DIA-PASEF analysis, ion mobility windows were optimized using py_diAID, covering 99.72% of precursor ions (Meier et al, 2020; Skowronek et al, 2022). The method covered an m/z range of 306.2-1549.8 and an ion mobility range of 0.70-1.60 V·s·cm⁻² (**Supplementary Table S1**). Collision energy was increased linearly with ion mobility, from 20 eV at 0.60 V·s·cm⁻² to 25 eV at 0.85, 54 eV at 1.17, and 60 eV at 1.50 V·s·cm⁻². The mass spectrometry proteomics data have been deposited to the ProteomeXchange Consortium via the MassIVE partner repository with the data set identifier MSV000104482 (Deutsch et al, 2026; Wang et al, 2018).

### Proteome and phospho-proteome data analysis

DIA-PASEF data were analyzed with DIA-NN (version 1.9.1) using the *A. nidulans* UniProt reference proteome (UP000000560) (Consortium, 2025; Demichev et al, 2020).

Carbamidomethylation of cysteine was set as a fixed modification, and methionine oxidation and protein N-terminal acetylation as variable modifications. For phospho-proteome data, phosphorylation of serine, threonine, and tyrosine was included as an additional variable modification. Mass tolerance was set to 15 ppm, with up to three variable modifications and two missed cleavages allowed. False discovery rate (FDR) was controlled at 1%. Protein and gene annotations were obtained from UniProt, KEGG, and FungiDB (Consortium, 2025; Kanehisa et al, 2025; Kanehisa & Sato, 2020; Kanehisa et al, 2022; Stajich et al, 2012).

### Proteomics and phospho-proteomics statistical and gene ontology analysis

Data processing was performed using Perseus (version 2.1.3.0) and Python (Tyanova et al, 2016). Label-free quantification (LFQ) intensities were used for quantitative analysis. Pairwise comparisons were performed using Student’s *t*-tests, and proteins or phosphorylation sites with *p* < 0.05 were considered differentially expressed or differentially phosphorylated. Among these, those with a fold change > 2 or < 0.5 were classified as strongly regulated, and the remainder as weakly regulated. Gene Ontology (GO) enrichment analysis of differentially regulated proteins and phosphoproteins was performed using STRING (version 12.5; https://string-db.org/), and GO terms with a false discovery rate (FDR) < 0.05 were considered significantly enriched (Szklarczyk et al, 2025).

### Quantitative PCR

For qPCR, biomass from three biological replicates was collected 2 hr after drug treatment, following the same procedure used for proteomics samples. Biomass was ground with a mortar and pestle in liquid nitrogen, and total RNA was extracted from 100 mg of ground biomass using the RNeasy Plus Universal Kit (QIAGEN, Venlo, Netherlands). Complementary DNA (cDNA) was synthesized from 2 μg of total RNA using the High-Capacity cDNA Reverse Transcription Kit (Applied Biosystems, MA, USA). qRT-PCR was performed with the primers listed in **Supplementary Table S2** using PowerUp SYBR Green Master Mix (Applied Biosystems, MA, USA) on a CFX96 Real-Time PCR System (Bio-Rad, CA, USA). Amplification consisted of 40 cycles of denaturation at 95 °C for 15 s, annealing and extension at 60 °C for 1 min. The histone H2B gene was used as the reference gene for normalization.

### Lipidomics sample preparation

For lipidomics, cultures were grown in triplicate, treated with drugs, and harvested at the same time points as the proteomics samples. Biomass was collected on Miracloth, washed with deionized water, and centrifuged at 4,000 rpm for 10 min at 4 °C. After the supernatant was discarded, the biomass pellets were stored at −80 °C until lysis. Biomass was ground with a mortar and pestle, and lipids were extracted from 50 μg of wet biomass with 150 μL of isopropanol. Samples were vortexed for three cycles of 30 s on and 30 s off at 4 °C and centrifuged at 10,000 × *g* for 5 min at 4 °C (Gegner et al, 2022). The supernatant was collected and stored at −80 °C until LC/MS analysis.

### LC/MS analysis for lipidomics

A 20 μL aliquot of each sample was injected onto an UltiMate 3000 UHPLC system (Thermo Fisher Scientific, MA, USA). Lipids were separated on a YMC-Triart C18 column (2.0 × 150 mm, 1.9 μm; YMC, Kyoto, Japan) at 50 °C with a flow rate of 0.3 mL/min. Mobile phase A consisted of 10 mM ammonium formate with 0.1% formic acid in water, and mobile phase B consisted of 10 mM ammonium formate with 0.1% formic acid in acetonitrile/isopropanol (1:1, v/v). The gradient was as follows: 0–4 min, 61–81.4% B; 4–5 min, 81.4–82% B; 5–8 min, 82% B; 8–9 min, 82–83% B; 9–12 min, 83% B; 12–15 min, 83–95% B; 15–16 min, 95–99% B; 16–17 min, 99–100% B; and 17–22 min, 100% B. The column was then re-equilibrated at 61% B for 1 min (Zhong et al, 2024). Mass spectrometry was performed on a compact QTOF mass spectrometer (Bruker, MA, USA) equipped with an electrospray ionization (ESI) source, operated in both positive and negative ion modes. Spectra were acquired over a mass range of m/z 20–1300. The dry gas temperature was 220 °C, and the dry gas flow rate was 10 L/min. The capillary voltage was 4,500 V in positive mode and 3,600 V in negative mode. The collision energy was 5.0 eV. MS/MS spectra were acquired in data-dependent (auto MS/MS) mode with collision energy stepping from 100% to 250%, a cycle time of 0.3 s and an absolute intensity threshold of 400 counts per 1,000 summations. The mass spectrometry proteomics data have been deposited to the ProteomeXchange Consortium via the MassIVE partner repository with the data set identifier MSV000104482 (Deutsch et al, 2026; Wang et al, 2018).

### Lipidomics data analysis

Raw data from each ionization mode were processed separately in MetaboScape 2025b (Bruker, MA, USA) to extract features defined by retention time (RT), m/z, and intensity in each sample. Compound names were assigned in MetaboScape by matching MS/MS spectra against the Bruker NIST 2020 MS/MS Spectral Library (Bruker, MA, USA). Lipids were annotated by accurate mass, matching observed m/z values to the theoretical m/z of class-appropriate ions within a 5 ppm tolerance. Annotation details are provided in the **Supplementary Material** and **Supplementary Figure S2**, and the annotated lipids are listed in **Supplementary Table S3** (Koelmel et al, 2020; Kopczynski et al, 2024; Köfeler et al, 2021; Ovčačíková et al, 2016; Segrado et al, 2022). Only lipids annotated at MSI level 3 or higher were included in statistical analysis (Sumner et al, 2007). Total class abundance of lipid was calculated as the sum of the intensities of all lipid species in each class. Volcano plots were generated from individual lipid species. Statistical significance was assessed using Welch’s t-test, with p < 0.05 considered significant.

## RESULTS

### Proteomic and Phosphoproteomic Profiling of MpkA + and MpkA - Strains During Membrane Stress

To investigate the role of MpkA in the response to ergosterol-disrupting agents, we used two isogenic *Aspergillus nidulans* strains: A1405 (*mpkA* +) and its deletion derivative A1404 (*mpkA -*). Both strains were cultured for 20 hr and then treated with either 20 μM lovastatin or 0.03 μM amphotericin B (cultures without these agents served as no-drug controls). These concentrations were selected based on an assay showing reduced viability to approximately 80% of the no-drug control (**Supplementary Figure S1**), ensuring that cellular responses were assessed under sublethal stress (Doan et al, 2025). Based on our previous finding that MpkA phosphorylation reached a plateau 10 min after drug treatment (Chelius et al, 2020), biomass was collected at this time point for phospho-proteomic and whole-proteome analyses. Additional biomass was collected after 2 hr of treatment for whole-proteome analysis to assess differential protein expression.

To characterize global changes in both protein abundance and phosphorylation during drug exposure, we performed discovery proteomics using data-independent acquisition-parallel accumulation-serial fragmentation (DIA-PASEF) (Lee et al, 2026; Meier et al, 2020). Across all experimental groups, 4,395 proteins were identified, with the number of proteins identified per group ranging from 4,021 to 4,224 (**Supplementary Table S4**). Within each strain and time point, most identified proteins ( > 92%) were shared among the treatment conditions, whereas fewer than 2% were uniquely identified in each condition, as illustrated by the Venn diagrams (**Figure 1**).

**Figure 1.**
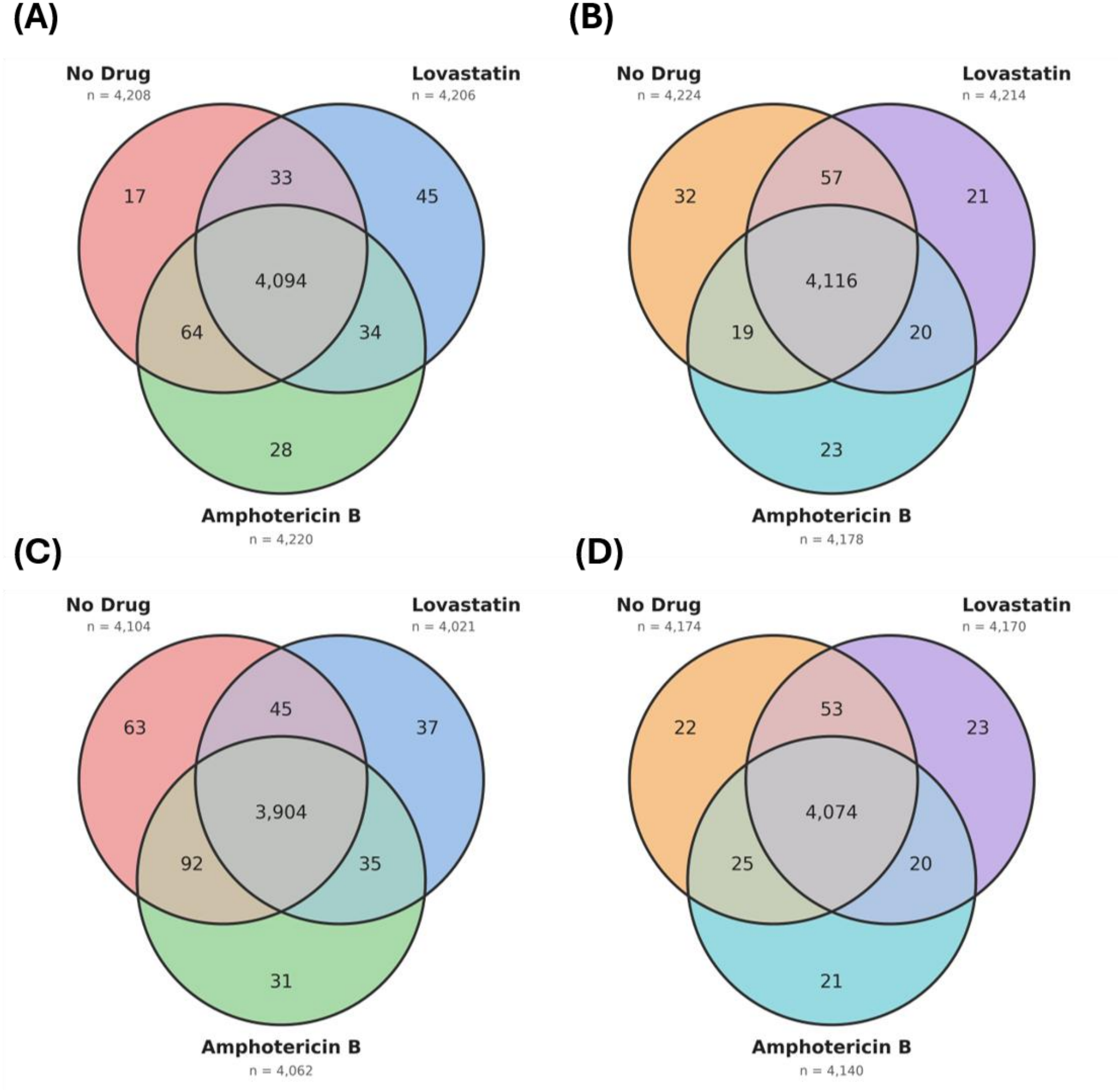
Overlap of proteins identified across drug treatments at 10 min and 2 hr after drug treatment. Venn diagrams of proteins identified in the whole-proteome of **(A**) A1405 (*mpkA* +) at 10 min at 10 min. **(B)** A1404 (*mpkA* -) at 10 min. **(C)** A1405 (*mpkA* +) at 2 hr. **(D)** A1404 (*mpkA* -) at 2 hr.

A total of 4,190 phosphorylation sites were identified across all groups, with the number of sites identified per group ranging from 2,972 to 3,409 (**Supplementary Table S5**). Compared with the whole proteome, the phosphoproteome showed a larger proportion of condition-specific identifications. Within each strain, 68.5% and 70.5% of phosphorylation sites were shared across the untreated, lovastatin-treated, and amphotericin B-treated conditions in A1405 and A1404, respectively. The proportion of phosphorylation sites uniquely identified in each condition ranged from 3.1% to 8.9% in A1405 and from 3.4% to 8.8% in A1404 (**Figure 2**).

**Figure 2.**
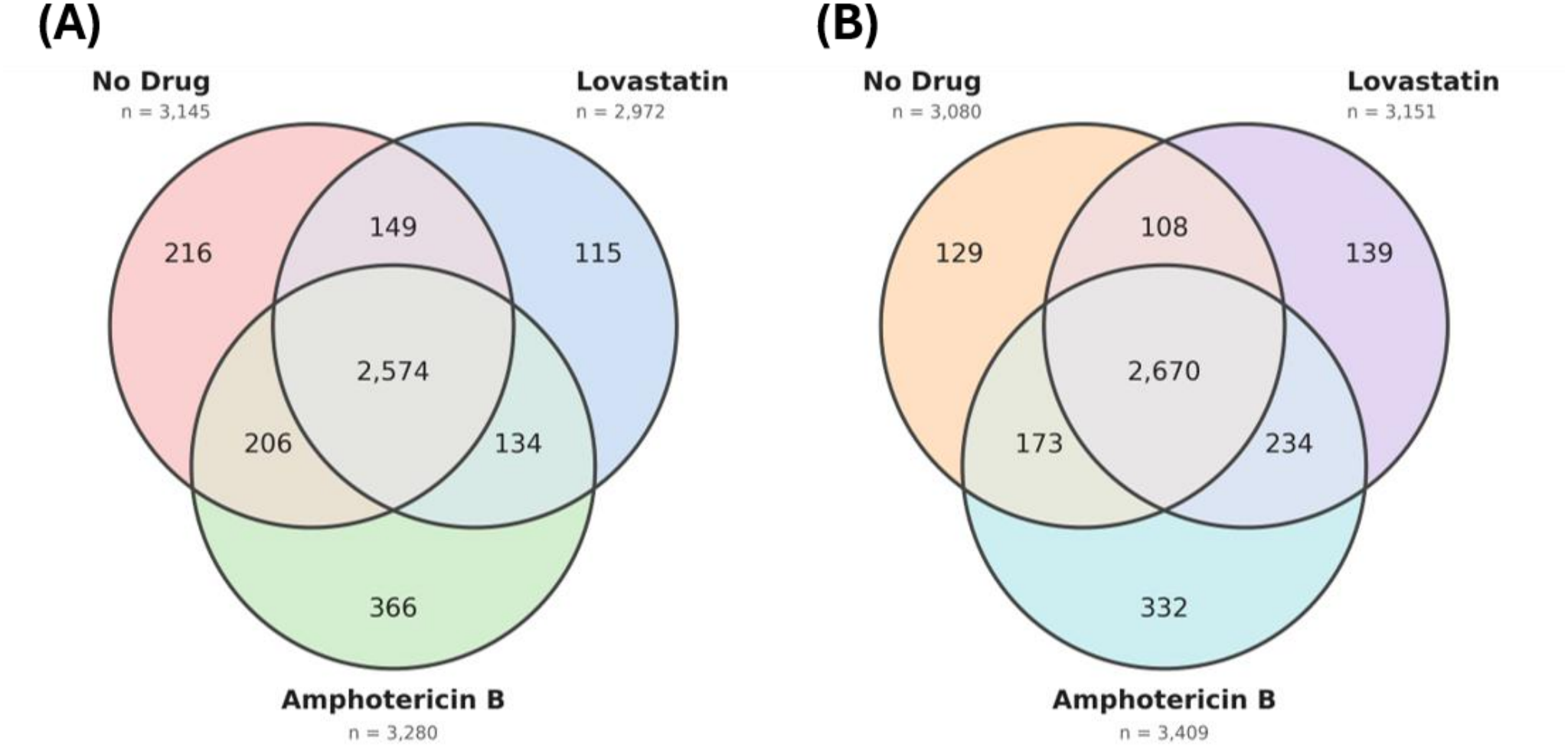
Overlap of phosphoylation sites identified across drug treatments at 10 min after drug treatment. Venn diagrams of phosphorylation sites identified in the phospho-proteome of **(A**) A1405 (*mpkA* +) and **(B)** A1404 (*mpkA* -).

### Differentially Expressed and Differentially Phosphorylated Phospho-sites Following Drug Treatment

Proteins with *p* < 0.05 were considered differentially expressed proteins (DEPs) or, for phosphosites, differentially phosphorylated phospho-sites (DPPs) (**Supplementary Table S6 and S7**). Fold change (FC) was calculated as the ratio of mean abundance in treatment to control. Significant proteins were classified as strongly downregulated (FC < 0.5), weakly downregulated (0.5 ≤ FC < 1), weakly upregulated (1 < FC ≤ 2), or strongly upregulated (FC > 2).

To assess drug effects, each treated condition was compared with the untreated control of the same strain. After 10 min, the A1405 (*mpkA* +) strain had more differentially expressed proteins (DEPs) than the A1404 (*mpkA -*) strain in response to lovastatin (703 vs. 326), whereas A1404 had more in response to amphotericin B (306 vs. 634) (**Supplementary Table S6 and Supplementary Figure S3**). After 2 hr, A1405 had more DEPs than A1404 for both lovastatin (814 vs. 191) and amphotericin B (694 vs. 447). Thus, for both drugs, the number of DEPs increased from 10 min to 2 hr in A1405 but decreased in A1404 (**Supplementary Table S6 and Figure 3**).

**Figure 3.**
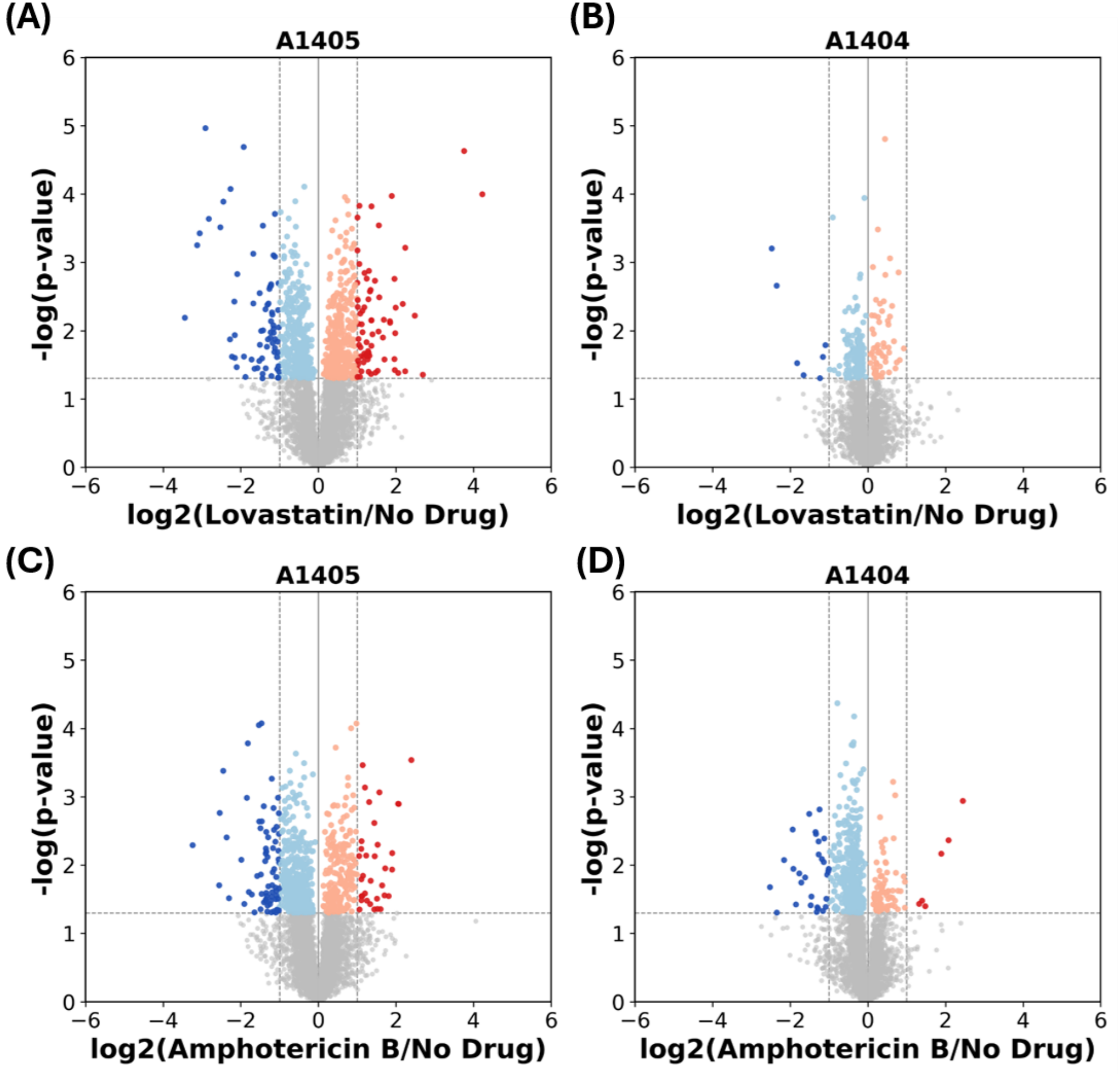
Changes in protein abundance at 2 hr after drug treatment. **(A).** Volcano plot at 2 hr after lovastatin treatment, comparing lovastatin with the no drug control in A1405 (*mpkA* +). **(B).** Volcano plot at 2 hr after lovastatin treatment, comparing lovastatin with the no drug control in A1404 (*mpkA* -). **(C).** Volcano plot at 2 hr after amphotericin B treatment, comparing amphotericin B with the no drug control in A1405 (*mpkA* +). **(D).** Volcano plot at 2 hr after amphotericin B treatment, comparing amphotericin B with the no drug control in A1404 (*mpkA* -). The x-axis is the log₂(fold change) in protein abundance (drug/no drug), and the y-axis is the -log(p-value). The horizontal dashed line indicates p = 0.05, and the vertical dashed lines indicate a log₂(fold change) = ±1. Significantly changed proteins, DEPs, (p < 0.05) are colored: dark red, strongly upregulated (fold change > 2); light red, weakly upregulated; light blue, weakly downregulated; dark blue, strongly downregulated (fold change < 0.5). Gray points indicate proteins without significant change.

Phosphorylation showed the opposite pattern. Consistent with Lee et al. (2026), loss of MpkA skewed differential phosphorylation toward increased phosphorylation. A1404 had 1.2-fold more differentially phosphorylated phsopho-sites (DPPs) than A1405 after lovastatin treatment (203 vs. 164) and 2.5-fold more after amphotericin B treatment (370 vs. 148). The number of DPPs with decreased phosphorylation was similar between strains for both drugs (**Supplementary Table S7 and Figure 4**).

**Figure 4.**
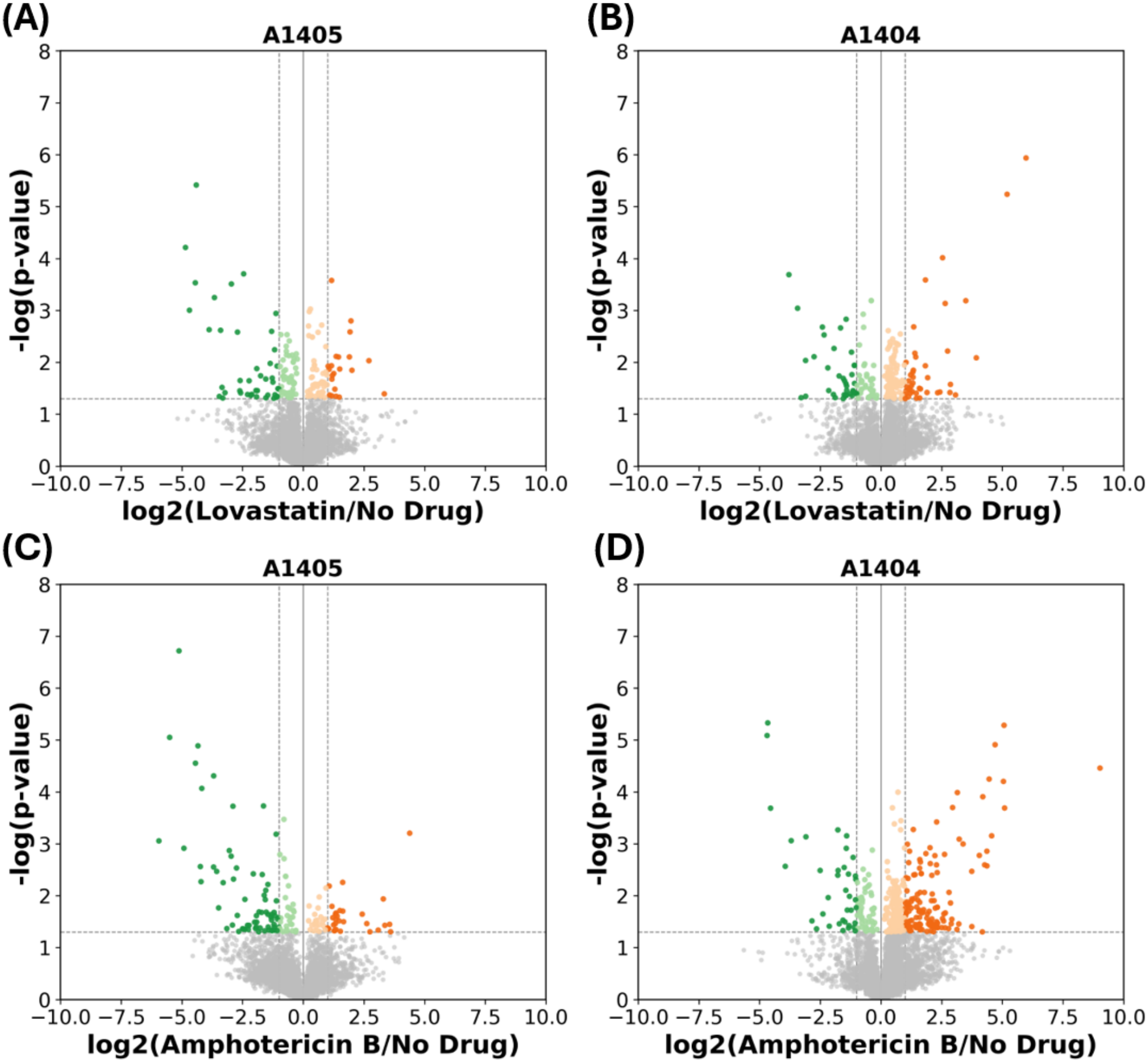
Changes in phospho-protein abundance at 10 min after drug treatment. **(A).** Volcano plot at 10 min after lovastatin treatment, comparing lovastatin with the no drug control in A1405 (*mpkA* +). **(B).** Volcano plot at 10 min after lovastatin treatment, comparing lovastatin with the no drug control in A1404 (*mpkA* -). **(C).** Volcano plot at 10 min after amphotericin B treatment, comparing amphotericin B with the no drug control in A1405 (*mpkA* +). **(D).** Volcano plot at 10 min after amphotericin B treatment, comparing amphotericin B with the no drug control in A1404 (*mpkA* -). Each point represents a phosphorylation site. The x-axis is the log₂(fold change) in phosphorylation (drug/no drug), and the y-axis is the -log(p-value). The horizontal dashed line indicates p = 0.05, and the vertical dashed lines indicate log₂(fold change) = ±1. Significantly changed phosphorylation sites, DPPs, (p < 0.05) are colored: dark orange, strongly increased (fold change > 2); light orange, weakly increased; light green, weakly decreased; dark green, strongly decreased (fold change < 0.5). Gray points indicate sites without significant change.

### MpkA-dependent carbon metabolism analysis in response to ergosterol-targeting drugs

Both lovastatin and amphotericin B disrupt ergosterol homeostasis, although through different mechanisms (Anderson et al, 2014; Krukemyer & Talbert, 1987). To investigate how MpkA contributes to metabolic responses to this stress, we examined changes in metabolic pathways by comparing drug-treated cultures with untreated controls within each strain (**Figure 5 and 6**). To allow time for changes in protein abundance to develop, we used whole-proteome data collected 2 hr after drug treatment (Chelius et al, 2020; Fujioka et al, 2007), which as expected were much more pronounced than at 10min after drug treatment (**Supplementary Figure S4**). DEPs identified in each comparison were mapped to metabolic pathways using KEGG Mapper to characterize the metabolic responses associated with drug exposure (Kanehisa & Sato, 2020; Kanehisa et al, 2022). Gene names were assigned according to the annotations in UniProt, KEGG, and FungiDB (Consortium, 2025; Kanehisa et al, 2025; Stajich et al, 2012).

**Figure 5.**
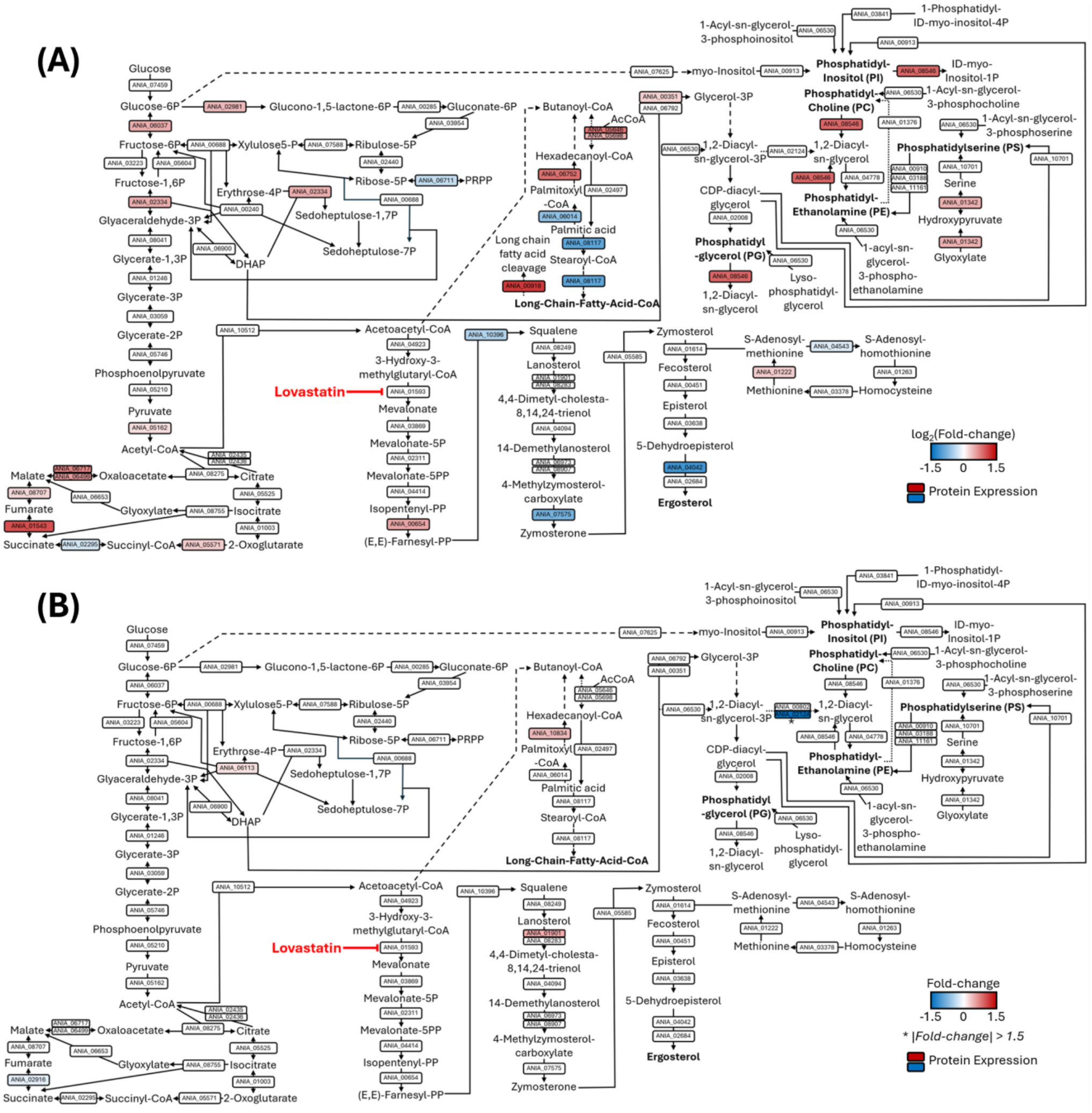
Metabolic pathway changes after 2 hr of lovastatin treatment. **(A).** Changes in protein abundance in A1405 (*mpkA* +) relative to the no drug control. **(B)**. Changes in protein abundance in A1404 (*mpkA* -) relative to the no drug control. In **(A)** and **(B)**, significantly changed proteins (p < 0.05) are colored by log₂(fold change) (red, increased; blue, decreased), * indicates |log₂ fold change| > 1.5, and the red bar marks HMG-CoA reductase inhibition by lovastatin. Solid arrows indicate single enzymatic reactions, and dashed arrows indicate multiple reactions.

**Figure 6.**
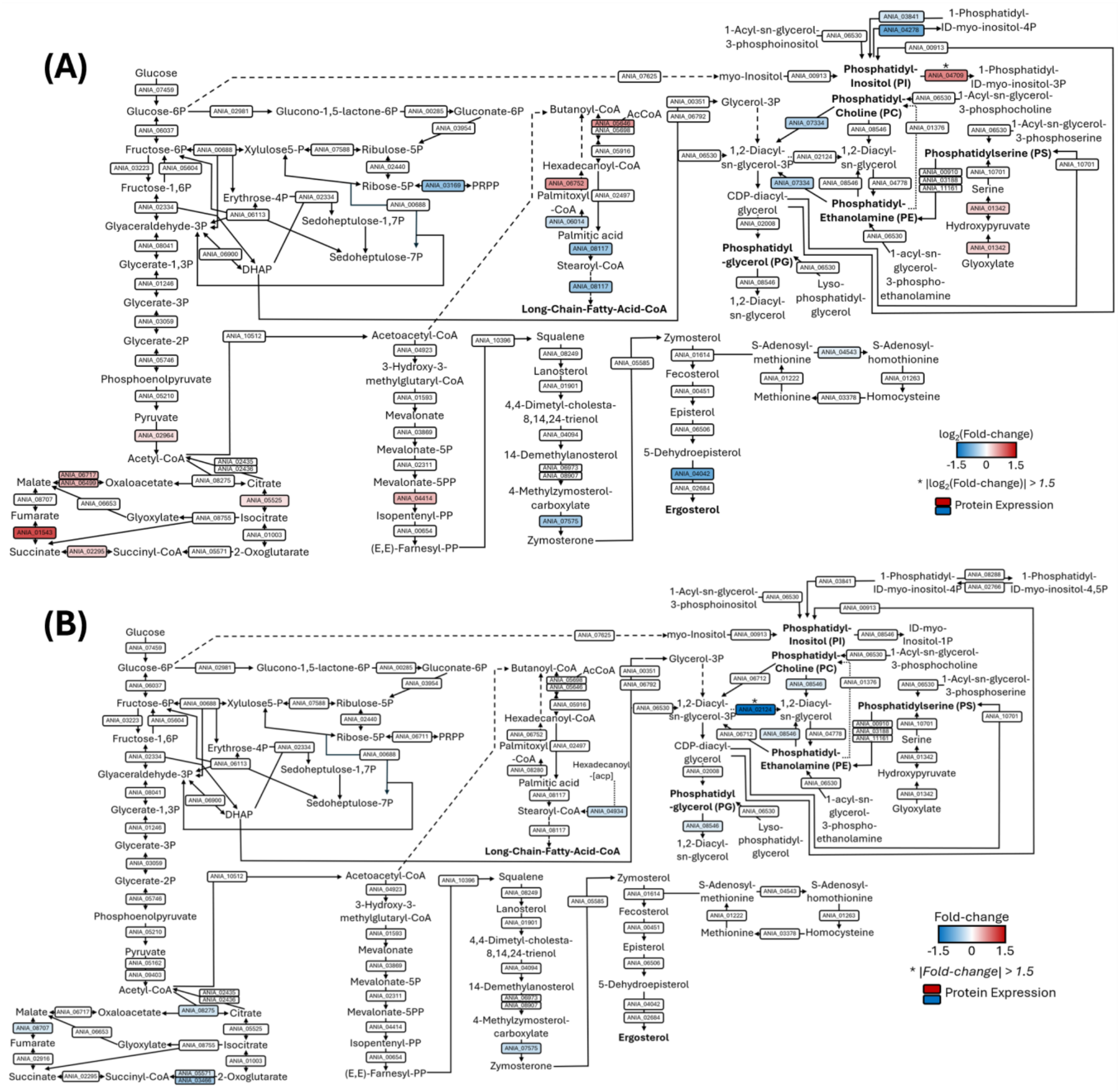
Metabolic pathway changes after 2 hr of amphotericin B treatment. **(A).** Changes in protein abundance in A1405 (*mpkA* +) relative to the no drug control. **(B)**. Changes in protein abundance in A1404 (*mpkA* -) relative to the no drug control. In **(A)** and **(B)**, significantly changed proteins (p < 0.05) are colored by log₂(fold change) (red, increased; blue, decreased), * indicates |log₂ fold change| > 1.5. Solid arrows indicate single enzymatic reactions, and dashed arrows indicate multiple reactions.

### Lovastatin-induced metabolic remodeling depends on MpkA

In the control strain, A1405 (*mpkA* +), lovastatin treatment increased the abundance of a number of proteins associated with central metabolism, including glycolysis and the tricarboxylic acid (TCA) cycle (**Figure 5A and Table 1**). These changes appear to reflect metabolic adaptation to lovastatin-mediated inhibition of the mevalonate pathway. Because acetyl-CoA is the initial precursor for mevalonate biosynthesis, the increased abundance of glycolytic proteins and pyruvate dehydrogenase may support precursor supply to the mevalonate pathway as part of a compensatory response (Mast et al, 2021). However, lovastatin inhibits HMG-CoA reductase, which catalyzes the conversion of 3-hydroxy-3-methylglutaryl-CoA (HMG-CoA) to mevalonate (Krukemyer & Talbert, 1987), and may therefore limit pathway flux despite the increased abundance of upstream enzymes. Consistent with this, no changes in protein abundance were observed in the mevalonate pathway from acetoacetyl-CoA to isopentenyl pyrophosphate. Upstream of farnesyl pyrophosphate, geranylgeranyl diphosphate synthase (ANIA_00654), which directs farnesyl pyrophosphate toward non-sterol isoprenoids, was upregulated, whereas several proteins of the ergosterol biosynthetic branch decreased in abundance (ANIA_10396, ANIA_07575 and ANIA_04042).

**Table 1.** Differentially expressed proteins (DEPs) in A1405 and A1404 after lovastatin treatment (FC, fold change).

| **Pathway** | **Gene Name** | **Description** | **A1405 FC** | **A1404 FC** |
|---|---|---|---|---|
| Glycolysis | ANIA_06037 | Glucose-6-phosphate isomerase | 1.39 | NC<sup>*</sup> |
|  | ANIA_02334 | Putative ketose-1,6-bisphosphate aldolase | 1.39 | NC |
|  | ANIA_05162 | Pyruvate dehydrogenase | 1.15 | NC |
| TCA Cycle | ANIA_05571 | Alpha-ketoglutarate dehydrogenase | 1.24 | NC |
|  | ANIA_02295 | succinate-CoA ligase | 0.84 | NC |
|  | ANIA_01543 | Succinate dehydrogenase | 2.05 | NC |
|  | ANIA_08707 | Fumarase | 1.18 | NC |
|  | ANIA_06717 | Malate dehydrogenase A | 1.66 | NC |
|  | ANIA_06499 | Malate dehydrogenase C | 1.49 | NC |
|  | ANIA_02916 | Succinate dehydrogenase | NC | 0.90 |
| Mevalonate and Ergosterol synthesis | ANIA_00654 | Geranylgeranyl diphosphate synthase | 1.44 | NC |
|  | ANIA_10396 | Squalene synthase | 0.73 | NC |
|  | ANIA_07575 | C-3 sterol dehydrogenase | 0.57 | NC |
|  | ANIA_04042 | C-22 sterol desaturase | 0.46 | NC |
|  | ANIA_01901 | Sterol 14 alpha-demethylase | NC | 1.45 |
| Fatty Acid Metabolism | ANIA_05646 | Acetyl-CoA acyltransferase | 1.75 | NC |
|  | ANIA_05698 | Acetyl-CoA acyltransferase | 1.37 | NC |
|  | ANIA_06752 | Acyl-CoA oxidase | 1.79 | NC |
|  | ANIA_06014 | Long-chain fatty acid-CoA ligase | 0.64 | NC |
|  | ANIA_08117 | Fatty acid elongase | 0.52 | NC |
|  | ANIA_00918 | Fatty acid hydrolase | 2.25 | NC |
|  | ANIA_10834 | Acyl-CoA dehydrogenase | NC | 1.33 |
| Phospholipid Metabolism | ANIA_00351 | Glycerol-3-phosphate dehydrogenase | 1.21 | NC |
|  | ANIA_08546 | Phospholipase | 1.86 | NC |
|  | ANIA_01342 | Serine–glyoxylate transaminase | 1.38 | NC |
|  | ANIA_02124 | Diacylglycerol diphosphate phosphatase | NC | 0.20 |

\* NC represents No significant change (p > 0.05).

There were changes in proteins associated with fatty acid metabolism, suggesting increased fatty acid hydrolysis/degradation with associated reduced chain elongation. For example, abundance of fatty acid hydrolase (ANIA_00918), and two acetyl-CoA acyltransferases (ANIA_05646 and ANIA_05698), which catalyze the final thiolytic step of fatty acid β-oxidation, all increased, whereas the abundance of the fatty acid elongase (ANIA_08117) decreased.

At the same time, changes in proteins associated with phospholipid biosynthesis suggested increased capacity to produce the major structural components of cell membranes. For example, glycerol-3-phosphate is an upstream precursor that provides the glycerol backbone for phosphatidylglycerol, phosphatidylinositol, phosphatidylcholine, phosphatidylethanolamine, and phosphatidylserine (Henry et al, 2012). The abundance of glycerol-3-phosphate dehydrogenase (ANIA_00351) increased, potentially supporting glycerol-3-phosphate production. In addition, the abundance of serine–glyoxylate transaminase (ANIA_01342) increased. This enzyme links serine and glyoxylate metabolism and may influence the availability of serine, a precursor for phosphatidylserine biosynthesis. The abundance of phospholipase (ANIA_08546), which is associated with phospholipid hydrolysis also increased, suggesting that lovastatin may affect phospholipid turnover as well as biosynthesis.

In contrast to A1405, lovastatin treatment of A1404 produced few changes in protein abundance (**Table 1 and Figure 5B**). Glycolytic, TCA cycle, and mevalonate pathway enzymes were largely unchanged. Also, changes in fatty acid and phospholipid metabolism proteins were limited.

To further investigate the cellular response to lovastatin, we used qPCR to measure transcript levels of eight phospholipid biosynthesis genes after 2hr of exposure (**Figure 7A**). In A1405 (*mpkA* +), lovastatin significantly increased transcript levels of ANIA_10701 (CDP-diacylglycerol-serine O-phosphatidyltransferase), ANIA_06530 (lysophospholipid acyltransferase), and ANIA_00913 (CDP-diacylglycerol-inositol 3-phosphatidyltransferase), and four of the remaining five genes showed non-significant increases. In contrast, none of these genes changed significantly in A1404 (*mpkA* -). Together with the proteomic data, these results suggest that lovastatin increases phospholipid biosynthetic capacity in an MpkA-dependent manner.

**Figure 7.**
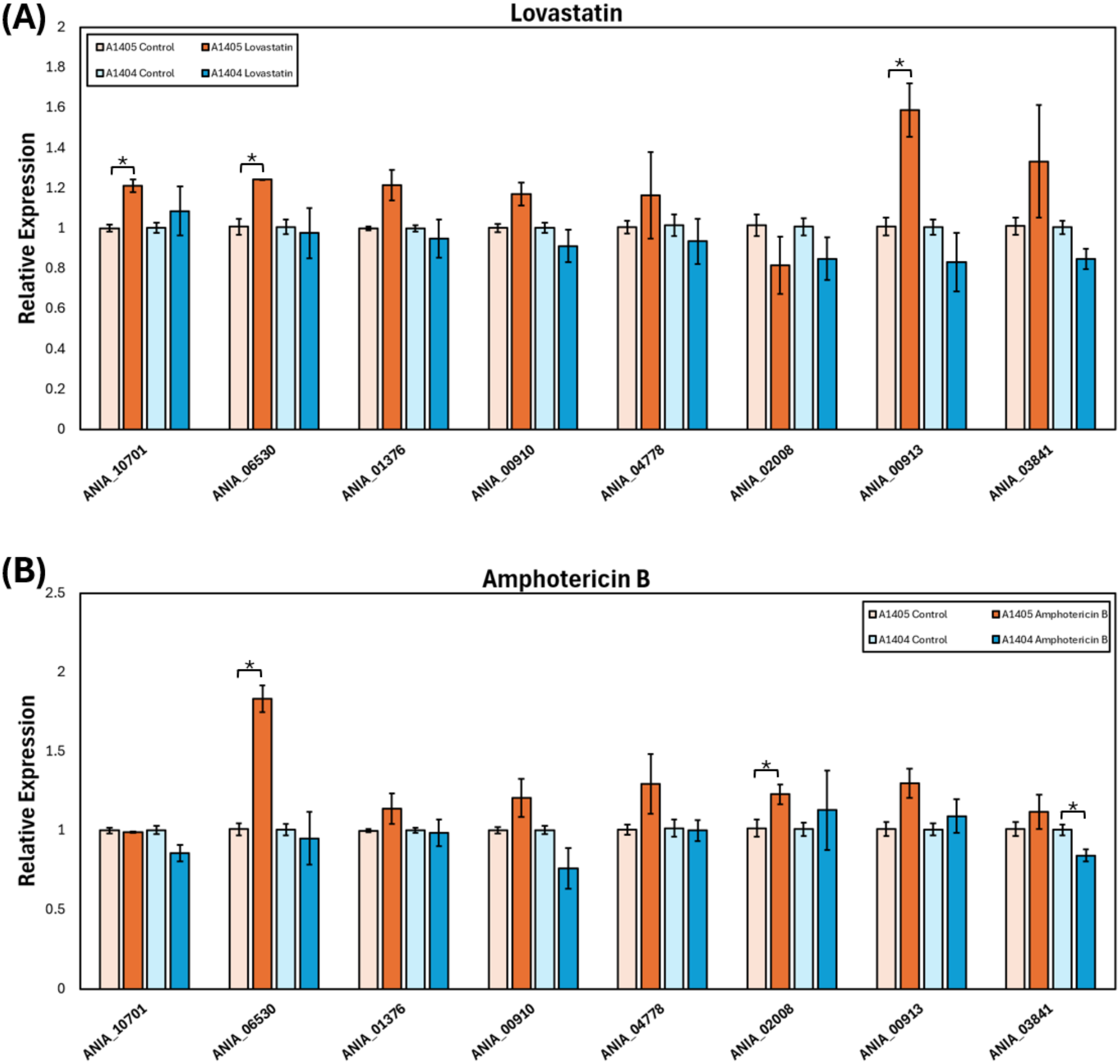
Changes in phospholipid metabolism gene expression after 2 hr of drug treatment. **(A).** Relative transcript levels of phospholipid metabolism genes after lovastatin treatment. **(B).** Relative transcript levels of the same genes after amphotericin B treatment. In both panels, light orange bars indicate A1405 no drug, orange bars A1405 drug treatment, light blue bars A1404 no drug, and blue bars A1404 drug treatment. Transcript levels were measured by qPCR, normalized to the histone H2B gene, and expressed relative to the no drug control of each strain (* p < 0.05.).

### Amphotericin B-induced metabolic remodeling depends on MpkA

In the control strain, A1405 (*mpkA* +), amphotericin B treatment elicited a varied metabolic response (**Table 2 and Figure 6A**). For example, while glycolytic protein abundances remained largely unchanged, the abundance of pyruvate dehydrogenase (ANIA_02964), which links glycolysis to the TCA cycle, increased. In addition, several other TCA cycle associated proteins also showed increased abundance (aconitate hydratase, ANIA_05525; succinyl-CoA synthetase, ANIA_02295, succinate dehydrogenase, ANIA_01543; malate dehydrogenases ANIA_06717 and ANIA_06499). Together, these findings suggest amphotericin B treatment may lead to increased capacity for central carbon metabolism, particularly in the TCA cycle.

**Table 2.** Differentially expressed proteins (DEPs) in A1405 and A1404 after amphotericin B treatment (FC, fold change).

| **Pathway** | **Gene Name** | **Description** | **A1405 FC** | **A1404 FC** |
|---|---|---|---|---|
| Glycolysis | ANIA_02964 | Pyruvate dehydrogenase | 1.14 | NC<sup>*</sup> |
| TCA Cycle | ANIA_05525 | Aconitate hydratase | 1.13 | NC |
|  | ANIA_02295 | Succinyl-CoA synthetase | 1.21 | NC |
|  | ANIA_01543 | Succinate dehydrogenase | 2.08 | NC |
|  | ANIA_06717 | Malate dehydrogenase A | 1.33 | NC |
|  | ANIA_06499 | Malate dehydrogenase C | 1.33 | NC |
|  | ANIA_08275 | Citrate synthase | NC | 0.83 |
|  | ANIA_05571 | 2-Oxoglutarate dehydrogenase A | NC | 0.86 |
|  | ANIA_03466 | 2-Oxoglutarate dehydrogenase B | NC | 0.69 |
|  | ANIA_08707 | Fumarate hydratase | NC | 0.85 |
| Mevalonate and Ergosterol synthesis | ANIA_04414 | Diphosphomevalonate decarboxylase | 1.32 | NC |
|  | ANIA_07575 | C-3 sterol dehydrogenase | 0.70 | 0.79 |
|  | ANIA_04042 | C-22 sterol desaturase | 0.54 | NC |
| Fatty Acid Metabolism | ANIA_06752 | Acyl-CoA oxidase | 1.65 | NC |
|  | ANIA_05646 | Acetyl-CoA acyltransferase | 1.52 | NC |
|  | ANIA_06014 | Long-chain fatty acid–CoA ligase | 0.81 | NC |
|  | ANIA_08117 | Fatty acid elongase | 0.67 | NC |
|  | ANIA_04934 | 3-Oxoacyl-[acyl-carrier protein] reductase | NC | 0.82 |
| Phospholipid Metabolism | ANIA_01342 | Serine-glyoxylate transaminase | 1.19 | NC |
|  | ANIA_07334 | Phospholipase D | 0.73 | NC |
|  | ANIA_03841 | Phosphatidylinositol 4-phosphatase | 0.84 | NC |
|  | ANIA_04278 | Phosphatidylinositol 4-kinase | 0.55 | NC |
|  | ANIA_04709 | Phosphatidylinositol 3-kinase | 1.64 | NC |
|  | ANIA_02124 | Diacylglycerol diphosphate phosphatase | NC | 0.22 |
|  | ANIA_08546 | Phospholipase | NC | 0.87 |

\* NC represents No significant change (p > 0.05).

As with lovastatin treatment, proteins of the mevalonate pathway were largely attenuated. However, two proteins involved in downstream ergosterol biosynthesis decreased in abundance. These include C-3 sterol dehydrogenase (ANIA_07575), which catalyzes the conversion of 4-methylzymosterol-carboxylate to zymosterone, and C-22 sterol desaturase (ANIA_04042), which catalyzes the penultimate step of ergosterol biosynthesis. These findings suggest that ergosterol biosynthetic capacity may have been reduced in response to amphotericin B treatment

Amphotericin B treatment also led to altered abundance in a number of proteins associated with fatty acid metabolism. For example, while both Acyl-CoA oxidase (ANIA_06752) and acetyl-CoA acyltransferase (ANIA_05646) increased, long-chain fatty acid–CoA ligase (ANIA_6014) and fatty acid elongase (ANIA_08117), decreased. This suggests amphotericin B treatment may have led to reduced capacity for fatty acid elongation.

Proteins associated with phospholipid metabolism also showed a varied response to amphotericin B treatment. For example, the abundance of serine-glyoxylate transaminase (ANIA_01342), increased. This enzyme links serine and glyoxylate metabolism and may influence serine availability for PS biosynthesis. Phospholipase D (ANIA_07334), which generates phosphatidic acid through phospholipid hydrolysis decreased which suggests altered phospholipid turnover. This may affect the supply of phosphatidic acid, a precursor for phosphatidylglycerol (PG) biosynthesis. This enzyme can also be associated with the hydrolysis of PC and PE to phosphatidic acid. Its decrease in abundance may indicate reduced PC and PE turnover. Proteins involved in phosphatidylinositol (PI) phosphorylation and dephosphorylation also showed contrasting changes. Phosphatidylinositol 4-phosphatase (ANIA_03841) and phosphatidylinositol 4-kinase (ANIA_04278), which participate in the interconversion of PI and 1-phosphatidyl-ID-myo-inositol-4P, both decreased. In contrast, phosphatidylinositol 3-kinase (ANIA_04709), which catalyzes the conversion of PI to 1,3-phosphatidyl-myo-inositol-3P, increased. Taken together, these findings suggest that amphotericin B alters phospholipid metabolism, including phospholipid turnover and phosphoinositide regulation.

In contrast to A1405 (*mpkA* +), amphotericin B treatment of strain A1404 (*mpkA* -), induced relatively few changes in protein expression (**Table 2 and Figure 6B**). Glycolytic protein abundances remained unchanged, although several TCA cycle-associated proteins decreased in abundance, including citrate synthase (ANIA_08275), two 2-oxoglutarate dehydrogenases (ANIA_05571 and ANIA_03466), and fumarate hydratase (ANIA_08707), in contrast to their behavior in A1405. No changes in protein abundance were observed in the mevalonate pathway, and only a single protein showed reduced abundance in the ergosterol biosynthetic pathway (C-3 sterol dehydrogenase, ANIA_07575). Proteins associated with fatty acid synthesis and phospholipid metabolism also remained largely unchanged. Notable exceptions are diacylglycerol diphosphate phosphatase (ANIA_02124) and a phospholipase (ANIA_08546), both of which decreased.

As with lovastatin, we used qPCR to measure transcript levels of the same eight phospholipid metabolism genes after 2 hr of amphotericin B exposure (**Figure 7B**). In A1405 (*mpkA* +), amphotericin B significantly increased transcript levels of two genes, ANIA_06530 and ANIA_02008, encoding a lysophospholipid acyltransferase and phosphatidylglycerophosphatase, respectively, suggesting increased capacity for phospholipid acylation and remodeling. In contrast, the only significant change in A1404 (*mpkA* -) was a decrease in ANIA_03841, encoding phosphatidylinositol 4-phosphatase. Together with the proteomic data, these results suggest that amphotericin B alters phospholipid metabolism in an MpkA-dependent manner.

### Gene Ontology analysis links phospholipid synthesis to changes in protein abundance and phosphorylation

To identify additional changes in biological processes at the protein abundance and phosphorylation levels, we performed Gene Ontology (GO) enrichment analysis using differentially expressed proteins (DEPs) and differentially phosphorylated phosph-osites (DPPs). Analysis of DEPs from whole-proteome datasets collected at 10 min and 2 hr after treatment identified terms associated with phospholipid biosynthesis (**Supplementary Figure S6**). GO analysis of DPPs likewise revealed phospholipid-related terms in all treatment-versus-control comparisons except amphotericin B-treated A1405 (**Figure 8**). Notably, phospholipid-related terms were enriched in lovastatin-treated A1404 despite the limited changes observed in phospholipid-associated protein abundance (**Figure 5B**). Together, these findings provide additional evidence that phospholipid-related processes respond to both treatments and suggest that MpkA may influence these responses at the protein abundance and phosphorylation levels.

**Figure 8.**
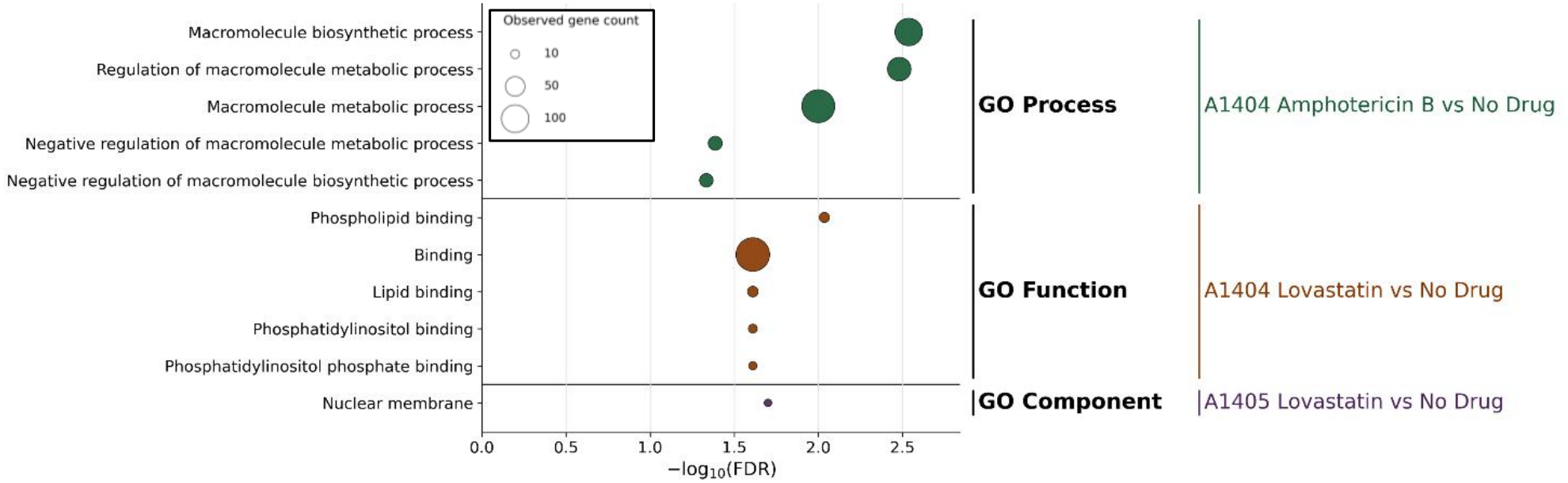
Gene Ontology (GO) enrichment analysis of differentially phosphorylated phospho-sites. Enriched GO biological process, molecular function, and cellular component terms among differentially phosphorylated phospho-sites (p < 0.05). The x-axis is -log(FDR), the y-axis is GO terms, dot size indicates the number of differentially phosphorylated phospho-sites associated with each term, and dot color indicates the comparison.

### Lysophospholipid profiles of A1405 and A1404 under lovastatin and amphotericin B treatment

Lipidomic analysis was performed in positive and negative ionization modes on both strains after 2 hr of treatment with lovastatin or amphotericin B. Lipid species annotated at MSI levels 1-3 were used for statistical analysis (Sumner et al., 2007). In all strains and conditions, the identified lipids consisted mainly of lysophospholipids: 13 lysophosphatidylcholine (LPC) and 7 lysophosphatidylethanolamine (LPE) species (**Supplementary Table S3**).

In A1405 (*mpkA* +), amphotericin B significantly increased total LPC (1.7-fold in both ionization modes) and total LPE (1.5-fold) relative to the untreated control (**Figure 9; Supplementary Table S8**). Lovastatin produced a smaller increase in total LPE (1.3-fold), significant only in negative mode (**Figure 9D**). In contrast, neither drug significantly changed total LPC or LPE in A1404 (*mpkA* -). Consequently, under amphotericin B treatment, total LPC was lower in A1404 than in A1405 (0.6- and 0.8-fold in positive and negative modes, respectively; **Figure 9A and C**).

**Figure 9.**
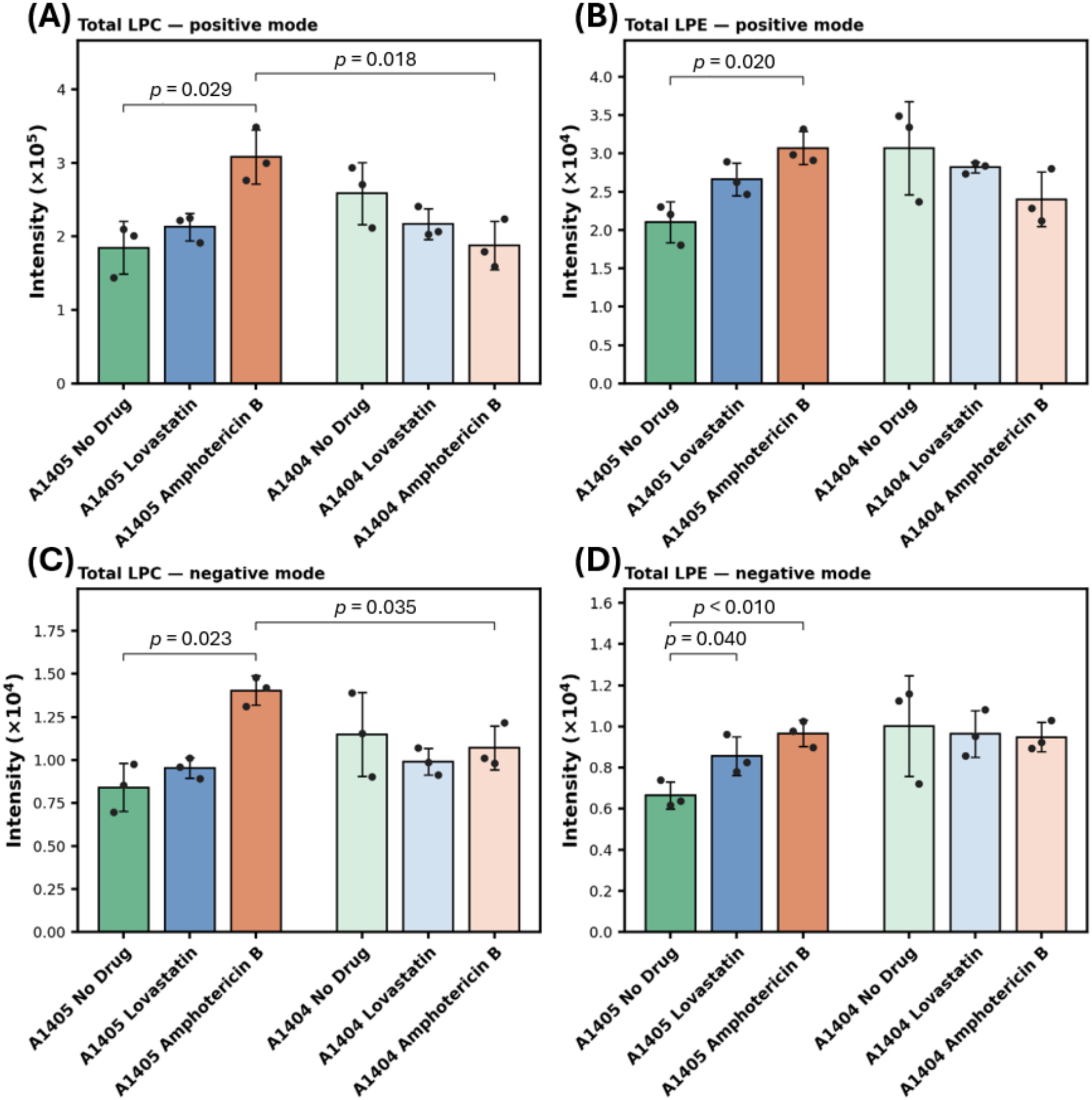
Total lysophospholipid abundance after 2 hr of drug treatment. **(A).** Total LPC abundance in positive ionization mode (13 species). **(B).** Total LPE abundance in positive ionization mode (7 species). **(C).** Total LPC abundance in negative ionization mode (3 species). **(D).** Total LPE abundance in negative ionization mode (3 species). Total abundance was calculated as the sum of intensities of all annotated species in each class in A1405 (*mpkA* +) and A1404 (*mpkA* -) under no drug, lovastatin, and amphotericin B conditions. Bars represent the mean and dots indicate individual biological replicates (*n* = 3).

We next compared individual lipid species (**Figure 10 and Supplementary Table S9**). Relative to untreated controls, lovastatin altered only a few LPC and LPE species, whereas amphotericin B produced more widespread changes. Notably, every significantly altered species increased in A1405 but decreased in A1404. Lovastatin increased two LPE species in A1405 (LPE 16:1 and 18:1; **Figure 10A and C**) but decreased two LPC species in A1404 (LPC 14:0 and 20:3; **Figure 10B and D**). Amphotericin B increased 11 LPC and LPE species in positive mode and 6 in negative mode in A1405 (**Figure 10E and G**), whereas in A1404 it decreased only three LPC species (LPC 15:0, 17:1, and 20:3; **Figure 10F and H**).

**Figure 10.**
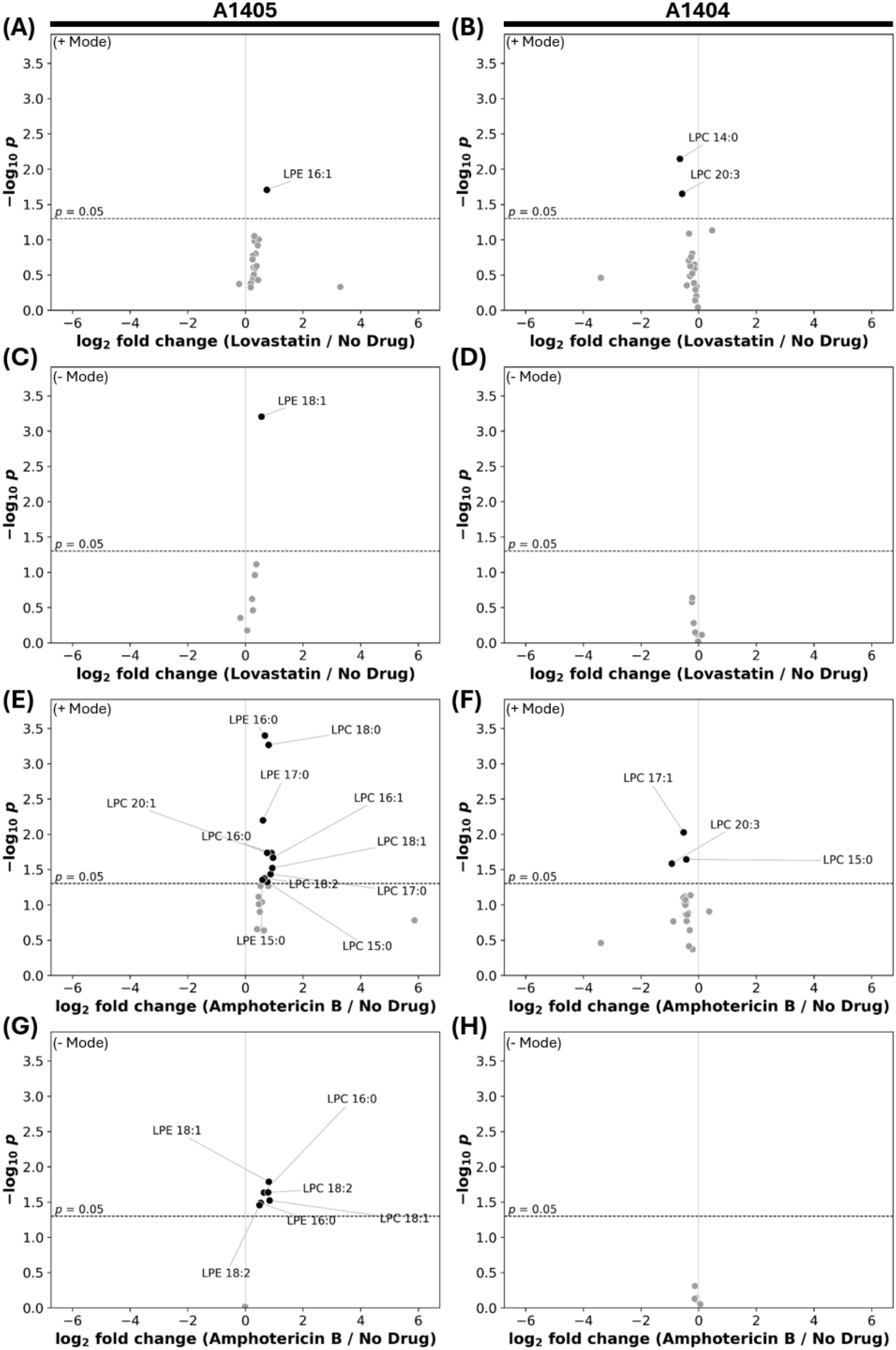
Abundance changes in individual lipid species after 2 hr of drug treatment. **(A).** A1405, lovastatin vs. no drug, positive ionization mode. **(B).** A1404, lovastatin vs. no drug, positive ionization mode. **(C).** A1405, lovastatin vs. no drug, negative ionization mode. **(D).** A1404, lovastatin vs. no drug, negative ionization mode. **(E).** A1405, amphotericin B vs. no drug, positive ionization mode. **(F).** A1404, amphotericin B vs. no drug, positive ionization mode. **(G).** A1405, amphotericin B vs. no drug, negative ionization mode. **(H).** A1404, amphotericin B vs. no drug, negative ionization mode. The x-axis is the log₂(fold change) of drug/no drug, and the y-axis is the -log₁₀(p-value). The dashed line indicates p = 0.05; significantly changed species are shown in black and labeled.

## DISCUSSION

The role of MpkA in the response to cell wall stress has been studied extensively (Guirao-Abad et al, 2020; Jang et al, 2024; Kim et al, 2015; Ko et al, 2009; LaFayette et al, 2010). However, its role in the response to agents that target ergosterol, a key component of the fungal plasma membrane, or its biosynthesis remains poorly understood in filamentous fungi (LaFayette et al, 2010; Sellers-Moya et al, 2021). Here, we examined the role of MpkA in *Aspergillus nidulans* exposed to two such agents, lovastatin and amphotericin B. By integrating proteomic, phosphoproteomic, and lipidomic analyses, we characterized the cellular responses to each agent and the extent to which they depend on MpkA.

Although MpkA has been shown to influence central metabolism (Lee et al, 2026; Mattos et al, 2020; Müller et al, 2012), its role in regulating metabolism during exposure to ergosterol-targeting agents has not been examined. After 2 hr of treatment with either agent, the *mpkA* + strain A1405 showed extensive changes in the abundance of metabolic proteins (**Figures 5 and 6**). Lovastatin increased the abundance of glycolytic and TCA cycle proteins, and amphotericin B increased pyruvate dehydrogenase and several TCA cycle enzymes. In contrast, these proteins were largely unchanged or decreased in the *mpkA* - strain A1404. These results suggest that the central metabolic response to ergosterol-targeting agents depends on MpkA.

Changes in phospholipid metabolism were of particular interest because sterols and phospholipids together determine membrane properties, and disrupting sterol composition can therefore reshape the phospholipid profile (Jacko et al, 2025). In the *mpkA* + strain A1405, lovastatin increased the abundance of phospholipid metabolism proteins (**Table 1 and Figure 5A**) and the transcript levels of several phospholipid synthesis genes (**Figure 7A**). This suggests that cells compensate for reduced sterol synthesis by enhancing phospholipid synthesis to maintain membrane integrity. In contrast, amphotericin B, which binds and extracts ergosterol from the membrane (Anderson et al, 2014), altered phospholipid metabolism proteins in both directions (**Table 2 and Figure 6A**) and increased transcripts of two phospholipid metabolism genes (**Figure 7B**). This mixed pattern may reflect simultaneous membrane damage and remodeling. In the *mpkA* - strain A1404, these responses were largely absent. Lovastatin caused few changes in phospholipid metabolism proteins or transcripts, and amphotericin B decreased the abundance of several lipid metabolism proteins (**Tables 1 and 2**; **Figures 6 and 7**). Interestingly, phospholipid-related GO terms were enriched among differentially phosphorylated phospho-sites in lovastatin-treated A1404 (**Figure 8**), suggesting that without MpkA, regulation of phospholipid metabolism may shift toward the phosphorylation level. Together, these results suggest that MpkA is involved in adjusting phospholipid metabolism in response to ergosterol perturbation, consistent with the role of the CWI MAPK Mpk1 in maintaining phospholipid homeostasis in *S. cerevisiae* (Nunez et al, 2008).

Lipidomic analysis revealed changes in lysophospholipid abundance following treatment with ergosterol-targeting agents. Lysophospholipids, including lysophosphatidylcholine (LPC) and lysophosphatidylethanolamine (LPE), are glycerophospholipids that lack one of their two fatty acyl chains (Hishikawa et al, 2014; van Meer et al, 2008). They are generated by phospholipid deacylation and serve as substrates for reacylation during phospholipid remodeling (Hishikawa et al, 2014). In A1405, amphotericin B increased total LPC and LPE abundance in both ionization modes, whereas lovastatin increased only total LPE, and only in negative mode (**Figure 9**). Neither agent significantly changed total LPC or LPE in A1404. At the level of individual species (**Figure 10**), amphotericin B increased 8 of 13 annotated LPC species and 5 of 7 LPE species in A1405 (both modes combined), whereas lovastatin increased only two LPE species. In contrast, every significantly altered species in A1404 decreased: two LPC species with lovastatin and three with amphotericin B, with LPC 20:3 reduced by both agents. Together, these results suggest that the lysophospholipid response to ergosterol-targeting agents, particularly amphotericin B, depends on MpkA, and that without MpkA it shifts toward decreased abundance.

At the time point examined (2 hr), both lovastatin and amphotericin B altered lysophospholipid abundance in A1405, but the changes were smaller under lovastatin. This difference may be due to the distinct mechanisms by which the two drugs affect the cell membrane. Amphotericin B binds ergosterol directly and extracts it from the membrane, causing acute membrane damage and permeabilization (Anderson et al, 2014). In addition, amphotericin B induces ROS production that depends on mitochondrial complex I (Shekhova et al, 2017). This acute damage may trigger a more immediate and intense lysophospholipid response, consistent with the 1.7- and 1.5-fold increases in total LPC and LPE, respectively, observed in A1405. In contrast, lovastatin acts upstream by inhibiting HMG-CoA reductase, leading to a more gradual depletion of ergosterol. This less abrupt perturbation of the membrane may explain the smaller increase in lysophospholipid abundance under lovastatin.

Notably, total LPC and LPE abundance in A1404 did not change significantly with either drug, and the few individual species that did change all decreased. MpkA, the terminal kinase of the CWI pathway, mediates fungal responses to cell wall and membrane stress (Doan et al, 2025; Fujioka et al, 2007; Levin, 2005; Víglaš & Olejníková, 2021), and in *S. cerevisiae*, deletion of *MPK1* disrupts phospholipid homeostasis (Nunez et al, 2008). Our results extend this observation to ergosterol-targeting agents. They suggest that the lysophospholipid response to lovastatin and amphotericin B depends on MpkA, and that without MpkA, *A. nidulans* cannot mount the increase in lysophospholipids seen in the control strain. Because untreated A1404 already showed somewhat higher LPC and LPE levels than A1405, part of this difference may reflect altered baseline lipid composition in the *mpkA* -strain.

Taken together, our results indicate that MpkA shapes the response to ergosterol-targeting agents at multiple levels, from central carbon metabolism to phospholipid remodeling. In the absence of MpkA, cells failed to upregulate glycolysis and the TCA cycle, showed limited changes in phospholipid metabolism proteins and transcripts, and did not increase lysophospholipid abundance, even though protein phosphorylation increased. Combining proteomic and lipidomic analyses allowed changes in phospholipid metabolism enzymes to be linked directly to altered lysophospholipid abundance, a connection that neither dataset would have revealed alone. This study provides a multi-omics perspective on MpkA function under ergosterol-targeting stress in a filamentous fungus, suggesting that the role of this conserved MAPK extends beyond cell wall maintenance to metabolic adaptation and membrane lipid homeostasis. Because the CWI pathway has no direct mammalian counterpart, it has been proposed as an antifungal target (Valiante et al, 2015), and our findings identify CWI signaling as a potential point of intervention in the response to agents acting on the plasma membrane.

## CONCLUSIONS

In this study, we used a multi-omics approach to investigate the role of MpkA in *A. nidulans* exposed to ergosterol-targeting agents. After 2 hr of lovastatin or amphotericin B treatment, the *mpkA* + strain showed significant changes in proteins involved in central carbon metabolism, ergosterol biosynthesis, fatty acid metabolism, and phospholipid metabolism, whereas these changes were largely absent in the *mpkA -*strain. Consistent with this, both agents increased lysophospholipid abundance in the *mpkA* + strain, with a stronger effect under amphotericin B, whereas total LPC and LPE abundance was unchanged in the *mpkA -*strain. Notably, loss of MpkA was associated with increased protein phosphorylation, suggesting that alternative signaling pathways may be activated in its absence. Together, these findings extend the role of MpkA beyond cell wall stress to membrane stress caused by ergosterol perturbation and suggest that MpkA coordinates metabolic and lipid responses to these agents. Identifying the signaling pathways responsible for the increased phosphorylation, and directly measuring sterol and phospholipid composition, will help clarify the underlying mechanisms.

## Statements

### Data availability statement

The original contributions presented in the study are included in the article/supplementary Material. All raw MS data were deposited to ProteomeXchange Consortium via MassIVE with the data set accession MSV000104482 (Deutsch et al, 2026; Wang et al, 2018). Further inquiries can be directed to the corresponding author.

## Author contributions

JL: Writing – original draft, Conceptualization, Investigation, Methodology, Formal analysis, Data curation, Validation, Visualization, Writing – review & editing. PU: Methodology, Writing – review & editing. SE: Methodology, Writing – review & editing. AD: Writing – review & editing. WH: Writing – review & editing. MB: Funding acquisition, Project administration, Writing – review & editing. RS: Writing – review & editing. SH: Supervision, Project administration, Writing – review & editing. MM: Supervision, Conceptualization, Investigation, Funding acquisition, Project administration, Writing – review & editing.

## Acknowledgments

Peptide samples were analyzed using a timsTOF Pro2 mass spectrometer at the Molecular Characterization and Analysis Complex (MCAC), University of Maryland, Baltimore County (UMBC). Lipid samples were analyzed using a compact QTOF mass spectrometer at the Molecular Characterization and Analysis Complex (MCAC), University of Maryland, Baltimore County (UMBC).

## Generative AI statement

The author(s) declared that generative AI was not used in the creation of this manuscript. Any alternative text (alt text) provided alongside figures in this article has been generated by Frontiers with the support of artificial intelligence and reasonable efforts have been made to ensure accuracy, including review by the authors wherever possible. If you identify any issues, please contact us.

