## Supplementary Materials for "Multi-Omics Analysis of MpkA-Dependent Phospholipid Metabolism in Response to Ergosterol-Disrupting Agents in *Aspergillus nidulans*"

frontiers

*** Correspondence:**
Mark R. Marten
marten@umbc.edu



#### Lipid annotation

Raw data from each ionization mode were processed separately in MetaboScape 2025b (Bruker, MA, USA) to obtain features defined by retention time (RT), m/z and intensity in each sample. Compound names were assigned by MetaboScape on the basis of MS/MS spectral library matching (Bruker NIST 2020 MS/MS Spectral Library; Bruker, MA, USA). Lipids were annotated by accurate mass (±5 ppm) against the theoretical m/z of class-appropriate ions: $[M+H]^+$ for lysophosphatidylcholine (LPC) and lysophosphatidylethanolamine (LPE) in positive mode, and $[M+HCOO]^-$ for LPC and $[M-H]^-$ for LPE and free fatty acids in negative mode.

To predict the retention times of lipids without MS/MS identification, LPC 16:0, 17:0, 18:0, 18:1 and 18:2 and LPE 16:0, identified by MS/MS library matching with formulas matching the annotated lipids, were used as anchors. A linear RT model was fitted on the anchor LPCs: $\text{RT (min)} = -4.250 + 0.574 \times C - 0.914 \times DB$, where C is the number of acyl carbons and DB the number of double bonds (**Figure S2**). An offset of +0.091 min, derived from LPE 16:0, was applied to LPE species, and a shift of +0.062 min, derived from anchors detected in both modes, was applied to negative-mode species. This approach is based on the regular dependence of reversed-phase retention on acyl chain length and unsaturation (Köfeler et al, 2021; Ovčačíková et al, 2016).

Each annotation was evaluated for three independent lines of evidence: (i) an MS/MS library match with a matching molecular formula in either ionization mode; (ii) an observed RT within ±0.20 min of the predicted RT for species with 16–18 acyl carbons and ≤2 double bonds; and (iii) a supporting class-appropriate ion of the same molecule within ±5 ppm, either a second adduct in the same mode (RT ±0.10 min) or the corresponding ion in the opposite mode (RT ±0.12 min after the mode shift) (Koelmel et al, 2020; Köfeler et al, 2021; Ovčačíková et al, 2016; Segrado et al, 2022). Annotations were assigned to tier A (MS/MS library match and supporting ion), tier B (two of the three lines of evidence), tier C (one line of evidence or weak RT support only) or tier D (accurate mass only, or an LPC/LPE with an RT more than 0.20 min from the prediction). In this study, we used tier A-C lipids for confidency. Tiers A–C correspond to Metabolomics Standards Initiative (MSI) levels 2 and 3, and only tier A–C lipids were used for statistical analysis (Sumner et al, 2007). Lipids are reported at the species level (Kopczynski et al, 2024). Monoacylglycerols were excluded from further analysis as possible contaminants, and lysophosphatidylinositols were not reported because no MS/MS-identified anchor was available. Tier A–C species were used for statistical analysis, and tolerances and tier assignments for all lipids are provided in **Supplementary Table S1**.

### Supplementary Figures

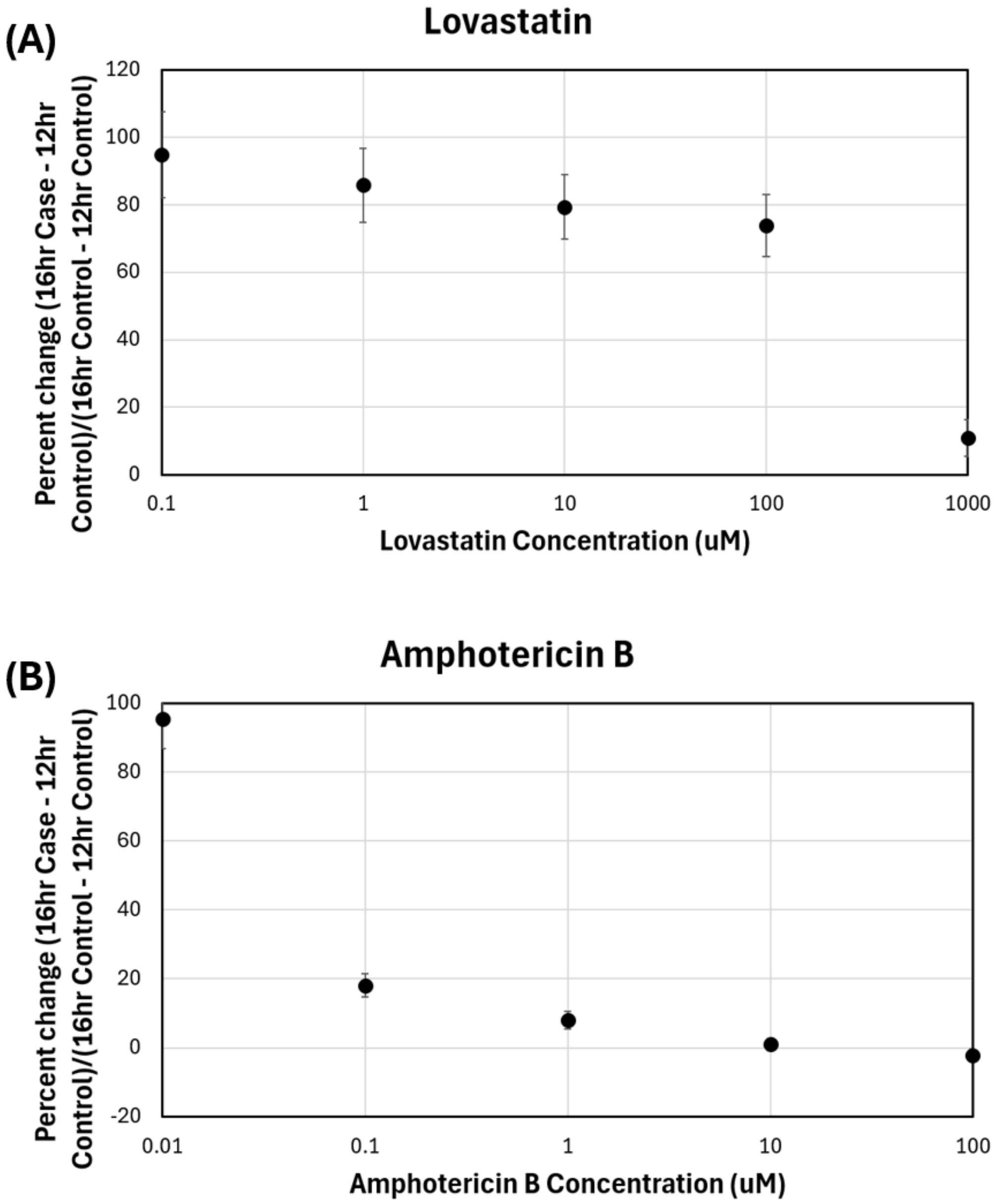



**Figure S1.** Dose-response of *A. nidulans* growth to lovastatin and amphotericin B. **(A).** Growth response to lovastatin. **(B).** Growth response to amphotericin B. Cultures were grown for 12 hr, treated with the indicated drug concentrations, and growth was measured after a further 4 hr. Growth is expressed as the percent change between 12 and 16 hr relative to the no drug control over the same interval. Points represent the mean ± SE of $n \geq 29$.

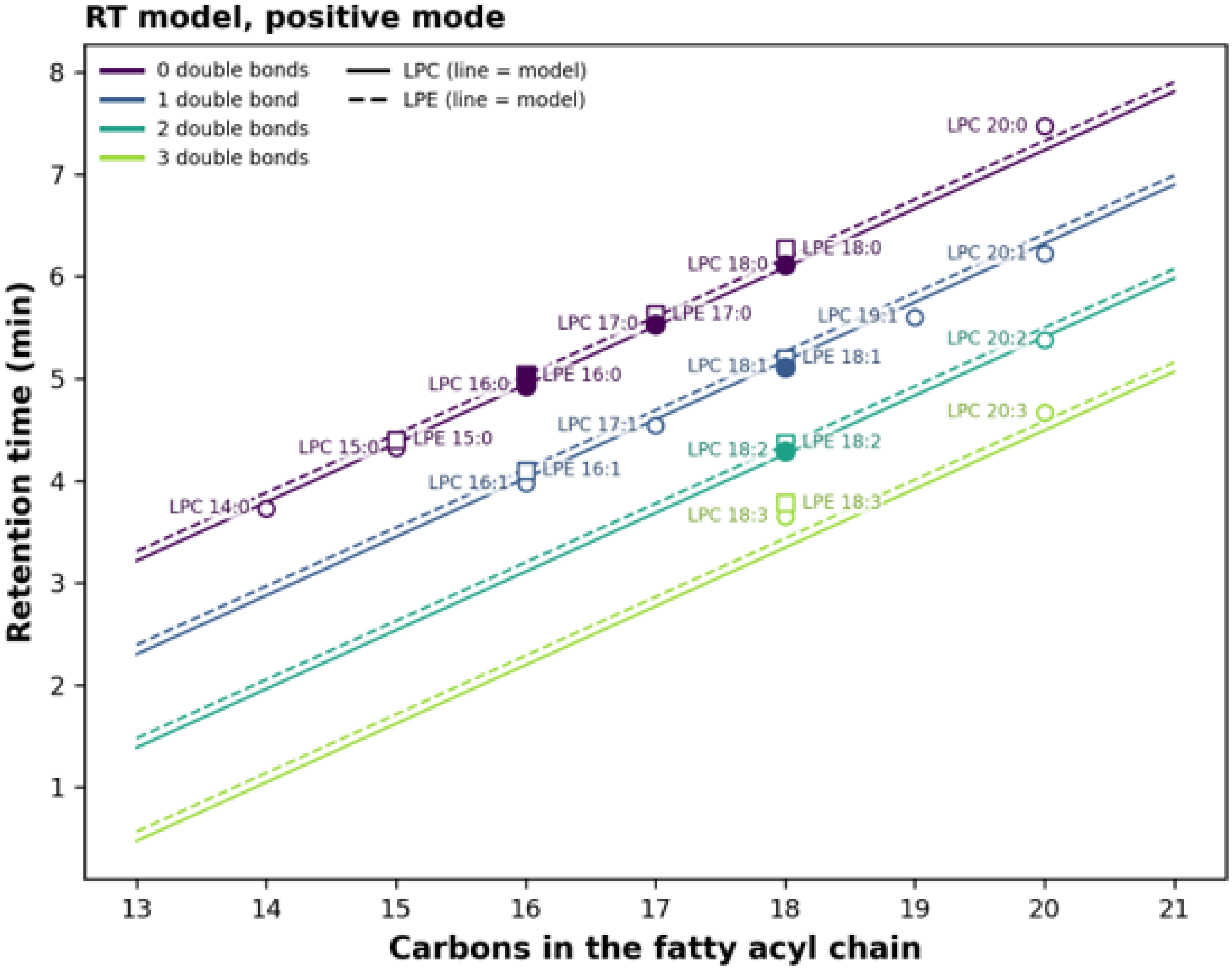


**Supplementary Figure S2.** Retention time prediction model for lysophospholipids (positive ionization mode). Retention time (RT) is plotted against the number of carbons in the fatty acyl chain for lysophosphatidylcholine (LPC; solid lines, circles) and lysophosphatidylethanolamine (LPE; dashed lines, squares) species. Line colors indicate the number of double bonds (purple, 0; blue, 1; teal, 2; green, 3). Filled symbols are anchor species identified by MS/MS spectral library matching in MetaboScape 2025b and used to fit the model; open symbols are observed features annotated by accurate mass that were not used for fitting. The model was $RT(LPC) = -4.250 + 0.574 \cdot C - 0.914 \cdot DB$, where C is the number of acyl carbons and DB is the number of double bonds, fitted on five MetaboScape-identified LPCs. LPE species were modeled with an offset of +0.091 min relative to LPC, and a shift of +0.062 min was applied for negative ionization mode. Annotations with an observed RT more than 0.20 min from the predicted value were assigned to tier D and excluded from statistical analysis (see **Table S3**).

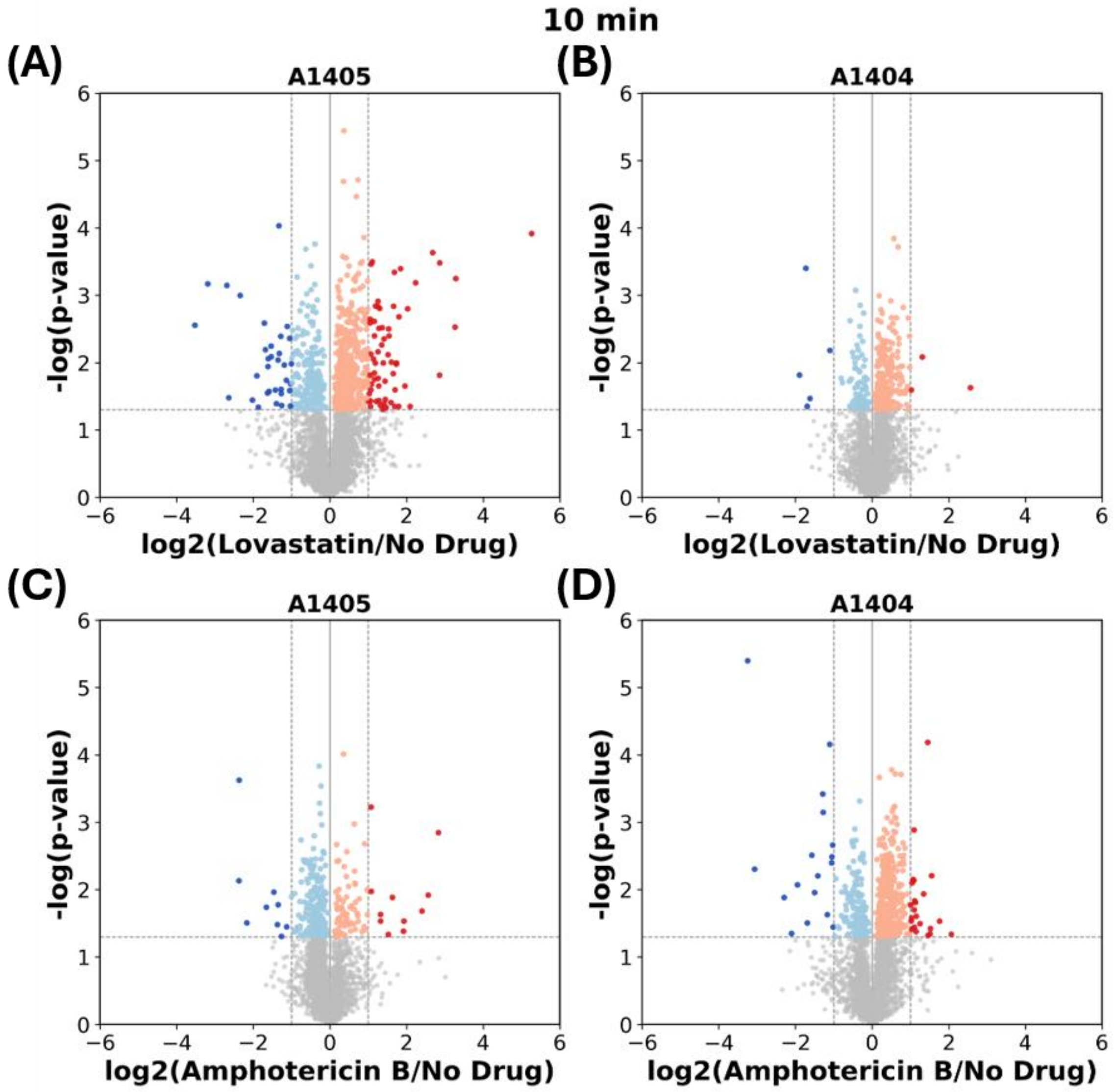


**Figure S3.** Changes in protein abundance at 10 min after drug treatment. **(A).** Volcano plot at 10 min after lovastatin treatment, comparing lovastatin with the no drug control in A1405 (*mpkA* +). **(B).** Volcano plot at 10 min after lovastatin treatment, comparing lovastatin with the no drug control in A1404 (*mpkA* -). **(C).** Volcano plot at 10 min after amphotericin B treatment, comparing amphotericin B with the no drug control in A1405 (*mpkA* +). **(D).** Volcano plot at 10 min after amphotericin B treatment, comparing amphotericin B with the no drug control in A1404 (*mpkA* -). The x-axis is the $\log_2$(fold change) in protein abundance (drug/no drug), and the y-axis is the -log(p-value). The horizontal dashed line indicates $p = 0.05$, and the vertical dashed lines indicate a $\log_2$(fold change) = ±1. Significantly changed proteins, DEPs, ($p < 0.05$) are colored: dark red, strongly upregulated (fold change > 2); light red, weakly upregulated; light blue, weakly downregulated; dark blue, strongly downregulated (fold change < 0.5). Gray points indicate proteins without significant change.

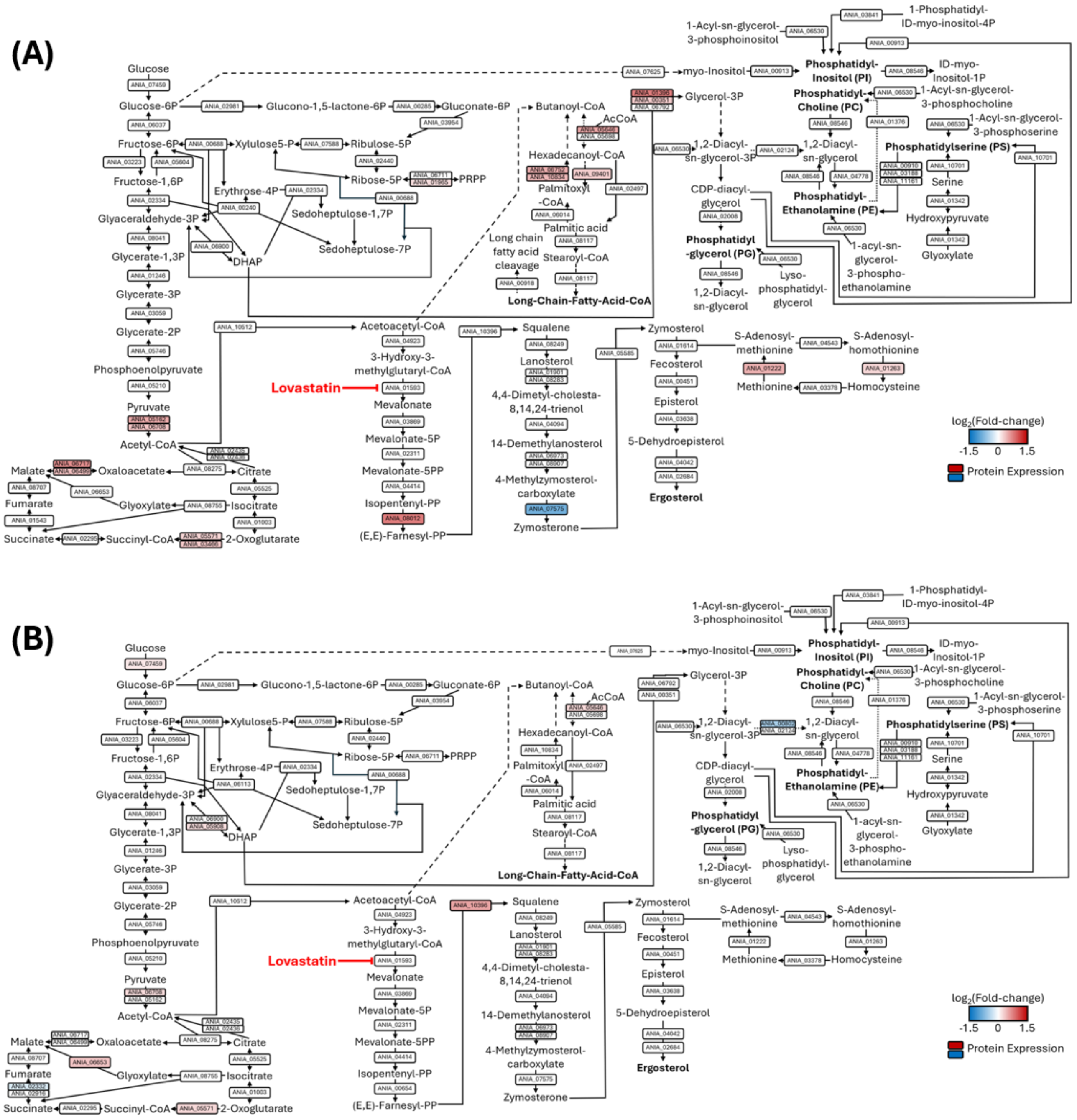


**Figure S4.** Metabolic pathway changes after 10 min of lovastatin treatment. **(A).** Changes in protein abundance in A1405 (*mpkA* +) relative to the no drug control. **(B).** Changes in protein abundance in A1404 (*mpkA* -) relative to the no drug control. In both panels, significantly changed proteins (p <

0.05) are colored by $\log_2$(fold change) (red, increased; blue, decreased), * indicates |$\log_2$(fold change)| > 1.5, and the red bar marks HMG-CoA reductase inhibition by lovastatin.

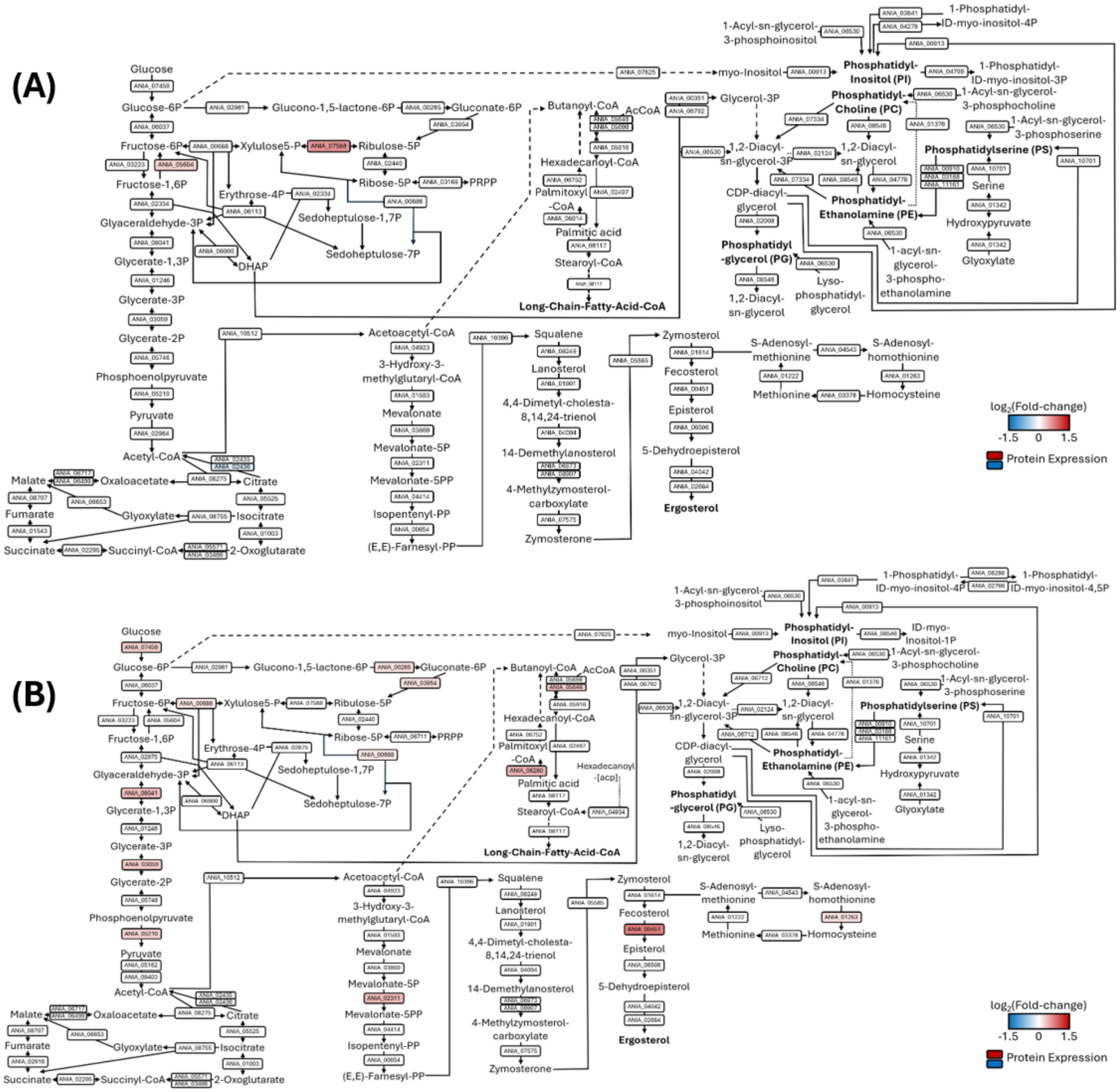


**Figure S5.** Metabolic pathway changes after 10 min of amphotericin B treatment. **(A).** Changes in protein abundance in A1405 (wild type) relative to the no drug control. **(B).** Changes in protein abundance in A1404 ($\Delta mpkA$) relative to the no drug control. In both panels, significantly changed proteins ($p < 0.05$) are colored by $\log_2(\text{fold change})$ (red, increased; blue, decreased), and asterisks indicate $|\log_2(\text{fold change})| > 1.5$.

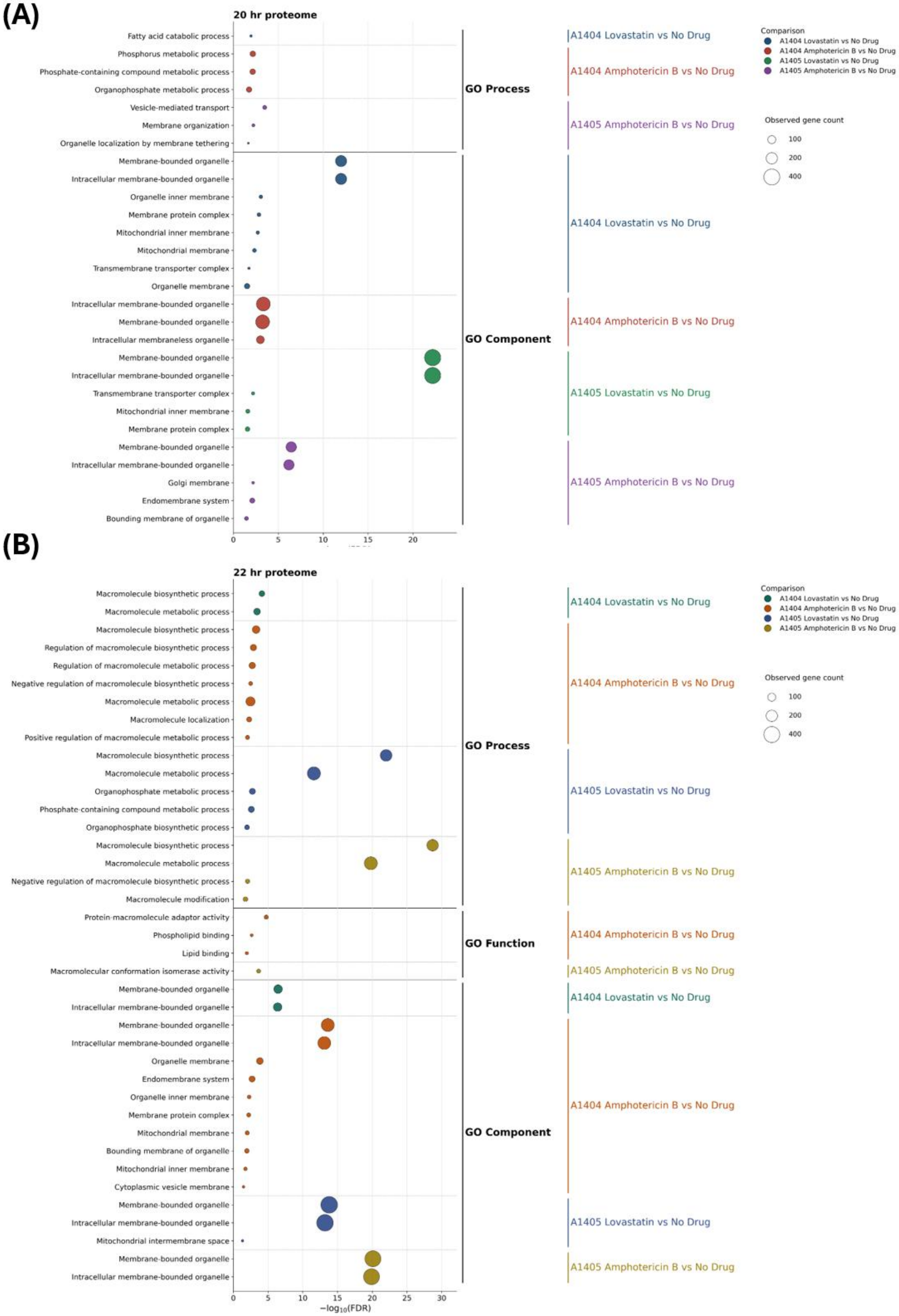

(A)
20 hr proteome
Fatty acid catabolic process
Phosphorus metabolic process
Phosphate-containing compound metabolic process
Organophosphate metabolic process
Vesicle-mediated transport
Membrane organization
Organelle localization by membrane tethering
Membrane-bounded organelle
Intracellular membrane-bounded organelle
Organelle inner membrane
Membrane protein complex
Mitochondrial inner membrane
Mitochondrial membrane
Transmembrane transporter complex
Organelle membrane
Intracellular membrane-bounded organelle
Membrane-bounded organelle
Intracellular membraneless organelle
Membrane-bounded organelle
Intracellular membrane-bounded organelle
Transmembrane transporter complex
Mitochondrial inner membrane
Membrane protein complex
Membrane-bounded organelle
Intracellular membrane-bounded organelle
Golgi membrane
Endomembrane system
Bounding membrane of organelle
0 5 10 15 20
GO Process
GO Component
A1404 Lovastatin vs No Drug
A1404 Amphotericin B vs No Drug
A1405 Amphotericin B vs No Drug
A1404 Lovastatin vs No Drug
A1404 Amphotericin B vs No Drug
A1405 Lovastatin vs No Drug
A1405 Amphotericin B vs No Drug
Comparison
A1404 Lovastatin vs No Drug
A1404 Amphotericin B vs No Drug
A1405 Lovastatin vs No Drug
A1405 Amphotericin B vs No Drug
Observed gene count
100
200
400
(B)
22 hr proteome
Macromolecule biosynthetic process
Macromolecule metabolic process
Macromolecule biosynthetic process
Regulation of macromolecule biosynthetic process
Regulation of macromolecule metabolic process
Negative regulation of macromolecule biosynthetic process
Macromolecule metabolic process
Macromolecule localization
Positive regulation of macromolecule metabolic process
Macromolecule biosynthetic process
Macromolecule metabolic process
Organophosphate metabolic process
Phosphate-containing compound metabolic process
Organophosphate biosynthetic process
Macromolecule biosynthetic process
Macromolecule metabolic process
Negative regulation of macromolecule biosynthetic process
Macromolecule modification
Protein-macromolecule adaptor activity
Phospholipid binding
Lipid binding
Macromolecular conformation isomerase activity
Membrane-bounded organelle
Intracellular membrane-bounded organelle
Membrane-bounded organelle
Intracellular membrane-bounded organelle
Organelle membrane
Endomembrane system
Organelle inner membrane
Membrane protein complex
Mitochondrial membrane
Bounding membrane of organelle
Mitochondrial inner membrane
Cytoplasmic vesicle membrane
Membrane-bounded organelle
Intracellular membrane-bounded organelle
Mitochondrial intermembrane space
Membrane-bounded organelle
Intracellular membrane-bounded organelle
0 5 10 15 20 25 30
$-\log_{10}(\text{FDR})$
GO Process
GO Function
GO Component
A1404 Lovastatin vs No Drug
A1404 Amphotericin B vs No Drug
A1405 Lovastatin vs No Drug
A1405 Amphotericin B vs No Drug
A1404 Amphotericin B vs No Drug
A1405 Amphotericin B vs No Drug
A1404 Lovastatin vs No Drug
A1404 Amphotericin B vs No Drug
A1405 Lovastatin vs No Drug
A1405 Amphotericin B vs No Drug
Comparison
A1404 Lovastatin vs No Drug
A1404 Amphotericin B vs No Drug
A1405 Lovastatin vs No Drug
A1405 Amphotericin B vs No Drug
Observed gene count
100
200
400

**Figure S5.** Gene Ontology (GO) enrichment analysis of differentially expressed proteins. **(A).** Enriched GO terms among differentially expressed proteins at 10 min after drug treatment. **(B).** Enriched GO terms among differentially expressed proteins at 2 hr after drug treatment. In both panels, enrichment was analyzed for each drug vs. no drug comparison in A1405 (*mpkA* +) and A1404 (*mpkA* -). The *x*-axis is $-\log_{10}(FDR)$, the y-axis is GO terms, dot size indicates the number of proteins associated with each term, and dot color indicates the comparison.
